# Microbial fermentation sets the pace of sedimentary organic matter degradation

**DOI:** 10.64898/2026.12.18.775359

**Authors:** Elliott P. Mueller, Nagissa Mahmoudi, Alia Sanger, J. Alden Harris, Boswell Wing

## Abstract

The microbial degradation of sedimentary organic matter (OM) is a key regulator of Earth’s climate. In anoxic sediments, OM is broken down through three intertwined stages—extracellular hydrolysis, fermentation and terminal oxidation. The net rate of this reaction series declines as sediments age, following a globally consistent power-law dependence. Despite its importance to long-term carbon cycling, the microbial mechanisms that limit the rate of OM degradation, and thus impose the power-law scaling, have yet to be resolved. Here, we disentangled the stages of degradation using enrichment cultures of sedimentary microbial communities. When we isolated and quantified the rate of fermentation, it followed a power-law with time that was consistent across taxonomically distinct communities and closely overlapped with OM degradation rates in natural sediments. Fermentative microorganisms may therefore impart the rate power law observed in global sediments, offering a framework for sedimentary OM degradation that can be applied across diverse environments.

## Main Text

Organic matter (OM) produced through photosynthesis in surface waters continually sinks to the benthic zone and accumulates in sediments (*1*). Much of this sedimentary OM is stored under anoxic conditions, where oxygen (O_2_) has been depleted within millimeters to centimeters of the sediment-water interface (*2*). However, even in the absence of O_2_, anaerobic microorganisms inhabiting sediments continue to break OM down. The small fraction of OM that escapes microbial degradation is sequestered into the crust, removing reduced carbon from the Earth’s surface. As a result, sedimentary OM degradation acts as a critical lever on the net fluxes of CO_2_ and O_2_ into and out of the atmosphere, with important consequences for climate over geologic timescales (*3*–*5*).

Microorganisms degrade OM for thousands of years as they are buried into the subsurface (*6*). However, the older sediments become, the slower microbial degradation proceeds. The inverse relationship between sediment age and degradation rate has been quantified using independent methods for over 40 years, revealing striking similarities among global datasets (*7*–*12*). Across eight orders of magnitude in time, OM degradation rates in anoxic marine and lacustrine sediments obey an inverse power-law relationship with sediment age k(*t*) = *b* × *t*^−*c*^, where *b* and *c* are constants, *t* is sediment age, and *k* is the first-order rate constant of degradation. The remarkable consistency of this relationship across diverse geochemical and depositional settings points to a common underlying mechanism controlling OM degradation and its power law scaling that has yet to be resolved.

Under anoxic conditions, OM degradation occurs through a cascade of microbially-mediated reactions, encompassed by three interconnected processes: 1.) extracellular enzymatic hydrolysis of macromolecules to monomers followed by 2.) fermentation of monomers to simple substrates (e.g. acetate) and 3.) terminal oxidation of those substrates to carbon dioxide (CO_2_) and methane through anaerobic respiration (*13*). These stages are distributed across a community of interdependent cells whose metabolisms are tightly linked. Such close association makes it difficult to disentangle the relative contributions of each process to the rate and extent of OM degradation (*14, 15*). Instead, most biogeochemical models define OM degradation as a simple reaction driven by terminal oxidation and governed by the redox potential of ambient electron acceptors (e.g. SO_4_) (*13, 16*–*20*). However, these models do not consistently explain the observed kinetics of OM degradation (*21*). For example, sulfate reduction and methanogenesis, the two dominant terminal oxidation pathways in marine sediments, can exhibit equivalent OM degradation rates despite substantial differences in energy yield (*11*). Moreover, while terminal oxidation pathways have been extensively studied, comparatively little attention has been given to microbial fermentation, the upstream metabolism in anoxic sediments.

Fermentation sits at the center of the OM degradation reaction series, connecting the breakdown of complex OM to terminal oxidation. Unlike respiratory metabolisms, fermentation does not require external electron acceptors and is not strictly oxidative (*22*). Instead, fermentative metabolisms convert hydrolyzed monomers into low-molecular-weight volatile fatty acids (VFAs) that fuel terminal oxidation. Fermentation is widely represented on the tree of life and remains thermodynamically favorable across diverse geochemical conditions, including temperature, substrate concentration, and redox state (*23*). As such, microorganisms capable of fermentation exist in nearly every anoxic setting on Earth (*24*). These findings raise the possibility that fermentation plays a key role in setting the rate of OM degradation in marine and lacustrine sediments. However, fermentative microorganisms remain elusive in sediments, because they lack diagnostic genomic or geochemical markers, leaving their environmental activity poorly constrained.

Here, we experimentally disentangled the stages of OM degradation by separating extracellular enzymatic hydrolysis, fermentation and terminal oxidation to determine which process(es) set(s) the rate of degradation and govern the fate of sedimentary OM. We enriched fermentative microbial communities from lacustrine, terrestrial and marine aquatic environments and fed them intact phytoplankton cells, which represent a major source of sedimentary OM. We then suppressed terminal oxidation by withholding external electron acceptors and serially transferring the cultures, leaving fermentation as the dominant metabolic process. Over long-term experiments, fermentation rates in these taxonomically distinct communities declined in parallel, following a power law between OM degradation rates and time that closely aligns with those observed in natural sediments for almost fifty years. Our results provide direct quantitative evidence that microbial fermentation sets the scaling law of anoxic sedimentary OM degradation and therefore acts as the rate-determining stage of sedimentary carbon cycling. Because fermentation operates independently of ambient oxidants, this mechanism offers a framework that can explain the congruent power laws across environments with disparate geochemical conditions.

### Fermentative communities simulate the scaling laws of sedimentary OM degradation rates

We designed enrichment cultures from sedimentary environments that isolated fermentation as the predominant metabolic process (Fig. 1). Microbial communities from lacustrine and cold spring sediments were enriched on phytoplankton biomass (*Synechococcus* sp. PCC 7002) as the sole carbon source. Since biomass comprises complex macromolecules, its degradation requires both extracellular hydrolysis and fermentation. To suppress terminal oxidizers, we excluded external electron acceptors, including O_2_, SO_4_^2−^, Fe^3+^, and NO_3_^−^, from the culture media and passaged the communities every two weeks for four months to dilute out sedimentary OM, minerals, and oxidants carried over from the original samples. Methane remained below detection throughout the experiments, and no known methanogens were detected, confirming the absence of all terminal oxidation pathways (Fig. S2). Each community was cultivated at 21°C and 28°C, yielding four distinct experimental conditions. Sequencing of 16S rRNA genes throughout the experiments revealed that, while the four conditions supported taxonomically distinct microbial communities (PERMANOVA, p < 0.001), all communities were dominated by taxa commonly associated with fermentation, including members of the *Clostridia, Bacilli*, and *Bacteroidia* (Fig. 1C, S2-3) (*24*). By suppressing terminal oxidation, we could directly quantify fermentation rates from the accumulation of fermentation products (i.e. VFAs and CO_2_) in the bottles (Fig. S4-7).

**Fig. 1:**
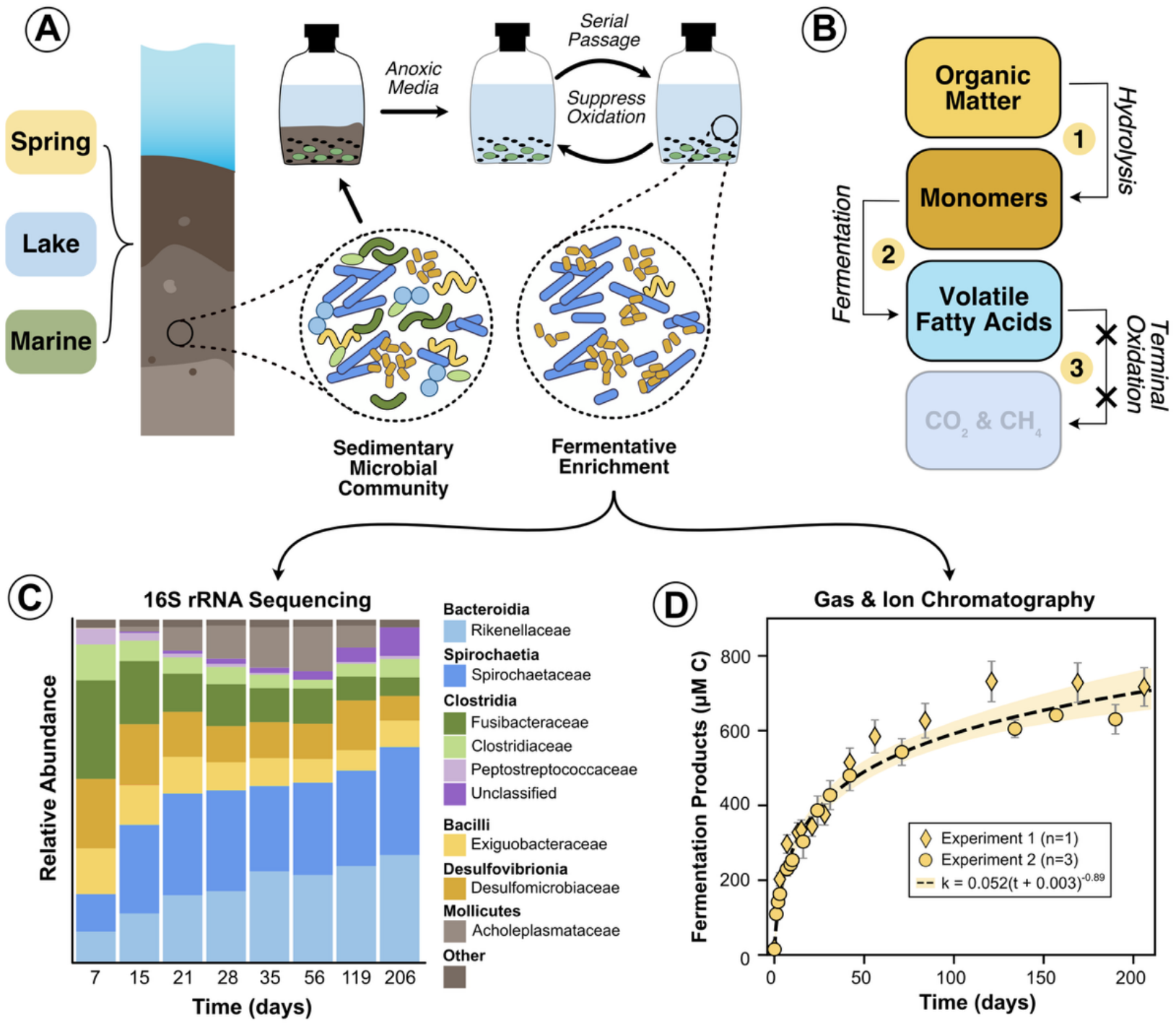
Enrichment and cultivation of fermentative microbial communities. (A) Experimental design: Microbial communities were obtained from three anoxic sedimentary environments and inoculated into minimal media that contained phytoplankton cells as a sole carbon source and lacked oxidants. (B) Cascade of anoxic organic degradation: By removing the third stage of degradation – terminal oxidation – we enriched (C) communities of fermentative microorganisms. The enriched communities were then monitored over long-term (t = 206 d) degradation experiments. (D) Fermentation rates were quantified by the accumulation of their products (CO_2_ and volatile fatty acids), which followed a clear power-law dependency with time. Representative data in panels (C) and (D) taken from cold spring enrichments grown at 21°C throughout 206-day experiments.

We then tracked fermentation rates during long-term experiments as each community degraded fresh phytoplankton biomass in closed batch cultures. Despite differences in the original environment, taxonomic composition, and incubation temperature, all four communities exhibited similar patterns of declining fermentation rates with time (Fig. 2). Over 200 days, the flux of fermentation products into the medium decreased by more than two orders of magnitude, from >50 to <0.5 µM C day^−1^. Normalization of these fluxes to the total organic carbon remaining in the system yielded apparent first-order rate constants (*k*) that fell from ∼8.3 to 0.1 yr^−1^ over the course of the experiment, following a clear power-law decay with time (Fig. 2). When extrapolated to longer timescales, this relationship overlaps closely with a compilation of global datasets of sedimentary OM degradation rates measured in environmental samples (Fig. 2, S8-9). Moreover, our fitted power-law exponents and coefficients fall within the range of values reported from marine and lacustrine sediments (Fig. 3).

**Fig. 2:**
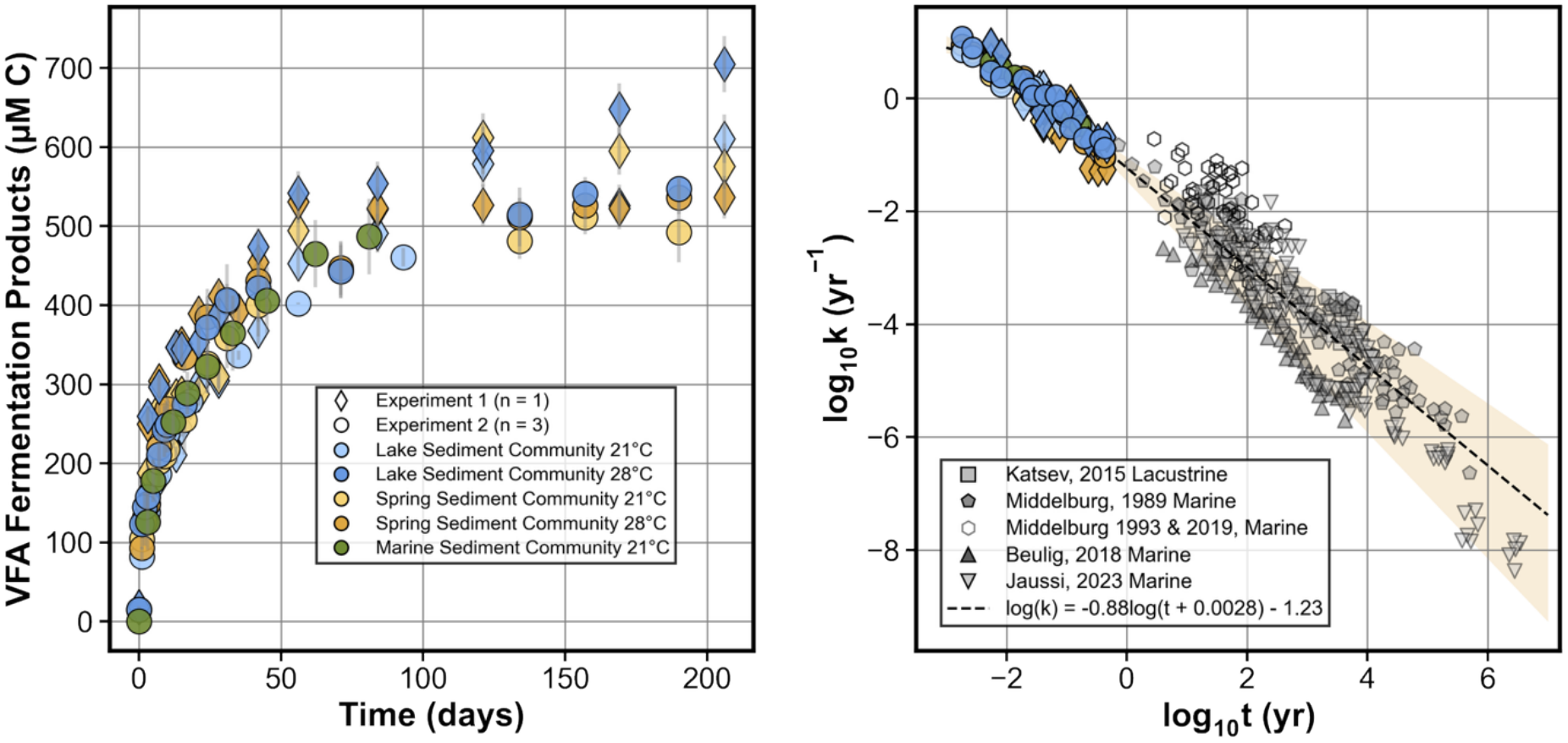
Fermentation rates in sedimentary enrichment cultures follow the power law observed in natural sediments. On the left, concentration of volatile fatty acid (VFA) fermentation products (µM carbon) from three microbial enrichments grown at 21°C and 28°C over the course of 206 days. Error bars represent standard deviation on three biological replicates. (Right) Carbon-normalized fermentation and degradation rates plotted against time. Experimental rate constants include both the production of total inorganic carbon (TIC) and VFAs through time. A power-law function (k = b(Δ+t)^c^) was fit to the sum of TIC and VFA experimental concentration data: Δ = 0.0028 ± 0.0021 yr, log(b) = -1.23 ± 0.10, c = -0.88 ± 0.10, and Δ.is an age offset that characterizes the onset of fermentation (for example, initiation of exoenzyme production) prior to the development of significant fermentative rates (SI Text S5). The regressions extrapolate the experimental power law to longer timescales, demonstrating its agreement with a compilation of environmental datasets from anoxic marine and lacustrine sedimentary cores (gray markers). Error envelope records the 95% confidence interval from 10,000 Monte Carlo draws that resample the uncertainty on each VFA and TIC concentration datapoint.

**Fig. 3:**
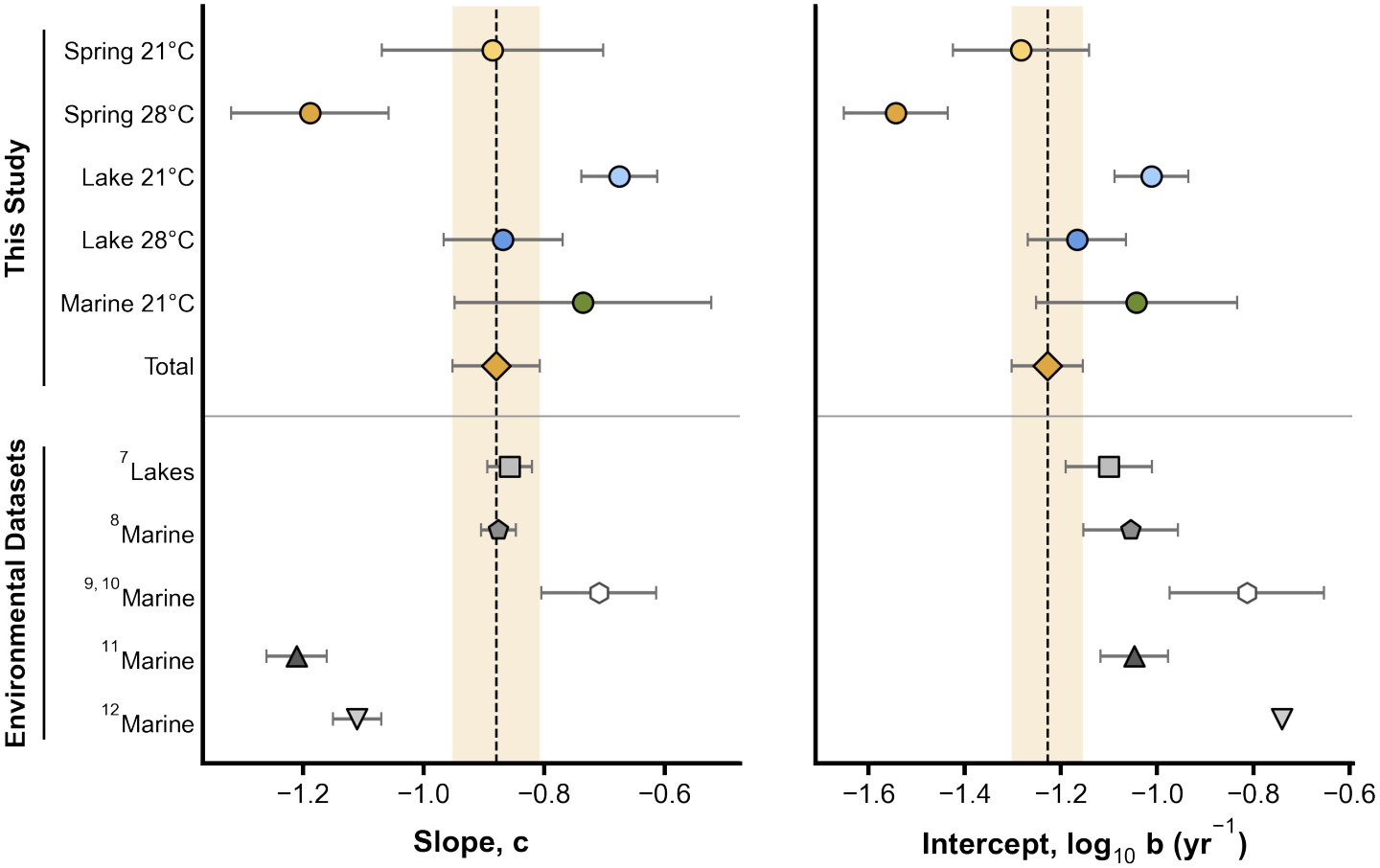
Power-law slopes and intercepts fitted to experimental data fall within the range observed in natural sediments. Power-law parameters (b and c in k = b(Δ+t)^c^) that describe how quickly degradation rates decline with age, derived from this empirical study (colored) and from environmental datasets (grayscale). Error bars on data from our study represent 95% of Monte Carlo simulations (n=10,000) fitting the power-law parameters directly onto VFA and TIC concentration data. Literature compilation data can be found in the Supplementary Materials.

To confirm these results, we initiated replicate experiments using the same enrichment communities after they underwent 15 months of additional serial passaging. Fermentation rates again declined according to the same power-law dependence over 200 days (‘Experiment 2’, Fig. 2), matching both the magnitude of natural OM degradation and its changes with time. We then repeated the full experimental design (Fig. 1A) using a third enrichment culture derived from marine surface sediments (Gulf of Saint Lawrence, Québec, Canada). Although this enrichment originated from a geochemically distinct environment, its fermentation rates closely overlapped with those from lacustrine and terrestrial communities (Fig. 2, 3, S5).

The consistency of these results, combined with the strong agreement between our experimental measurements and those of natural OM degradation, is notable, given the methodological contrasts between our approach and previous studies. Rather than inferring degradation from net OM loss (*7*–*9, 18*) or rates of terminal oxidation (*6, 11, 12*), we directly quantified the intermediate stage of degradation: microbial fermentation. These sediment-free cultures also removed confounding environmental factors that alter OM degradation in nature, such as the tortuosity of sedimentary pore space, organic–mineral associations, and endogenous sedimentary organic matter. Our findings therefore demonstrate that the scaling law observed in global anoxic sediments may be an intrinsic property of fermentative microbial communities.

### Extracellular hydrolysis controls the rate of fermentation

We next investigated the mechanisms responsible for the progressive decline in fermentation rates and the resulting power-law scaling. In natural sediments and in our enrichments, OM is primarily composed of macromolecular compounds, which must first be broken down into monomers by extracellular hydrolytic enzymes (i.e. ‘exoenzymes’) (*25*). In response, fermentative microorganisms produce exoenzymes to access the substrates that fuel their metabolism, coupling hydrolytic activity to fermentation itself. With time, the most labile components of OM are preferentially hydrolyzed and the remaining macromolecules become increasingly recalcitrant (*2*), slowing the release of monomers, the activity of fermenters, and the subsequent production of new exoenzymes. In other words, the decline in hydrolysis and fermentation may be self-reinforcing. We hypothesized that this feedback progressively hinders the degradation of OM as it ages, giving rise to the observed power-law relationship. To test this hypothesis, we decoupled fermentation from extracellular hydrolysis by heat-treating phytoplankton biomass, partially hydrolyzing the complex macromolecules before introducing them to the microbial enrichments.

Bypassing extracellular hydrolysis broke the power-law behavior. Rather than declining over time, fermentation rates of pre-hydrolyzed, heat-treated material accelerated as time passed, leading to 10-fold higher fermentation rates than in cultures fed intact biomass (Fig. 4, S4). This response is consistent with the rapid fermentation of monomers released abiotically during heat treatment. We further tested this interpretation by replacing phytoplankton biomass with representative monomers (either amino acids or glucose) at equivalent total organic carbon concentrations. Cultures supplied with monomers exhibited similar exponential rates of VFA excretion as those consuming heat-treated biomass but with higher product yields, suggesting that heat treatment only partially hydrolyzed the biomass. This is consistent with the eventual return of fermentation rates to the original power-law decline in heat-treated experiments, which we interpret as the microorganisms beginning to degrade the macromolecules remaining after heat treatment (Fig. 4C). Together, these studies demonstrate that the power-law decline emerges when fermentative microorganisms must hydrolyze extracellular macromolecules to access their substrates. Our experimental findings therefore support the hypothesis that the interdependence of extracellular hydrolysis and fermentation throttles OM degradation over time in natural settings, leading to the characteristic power-law dependence of OM degradation long identified in anoxic marine and lacustrine sediments.

**Fig. 4:**
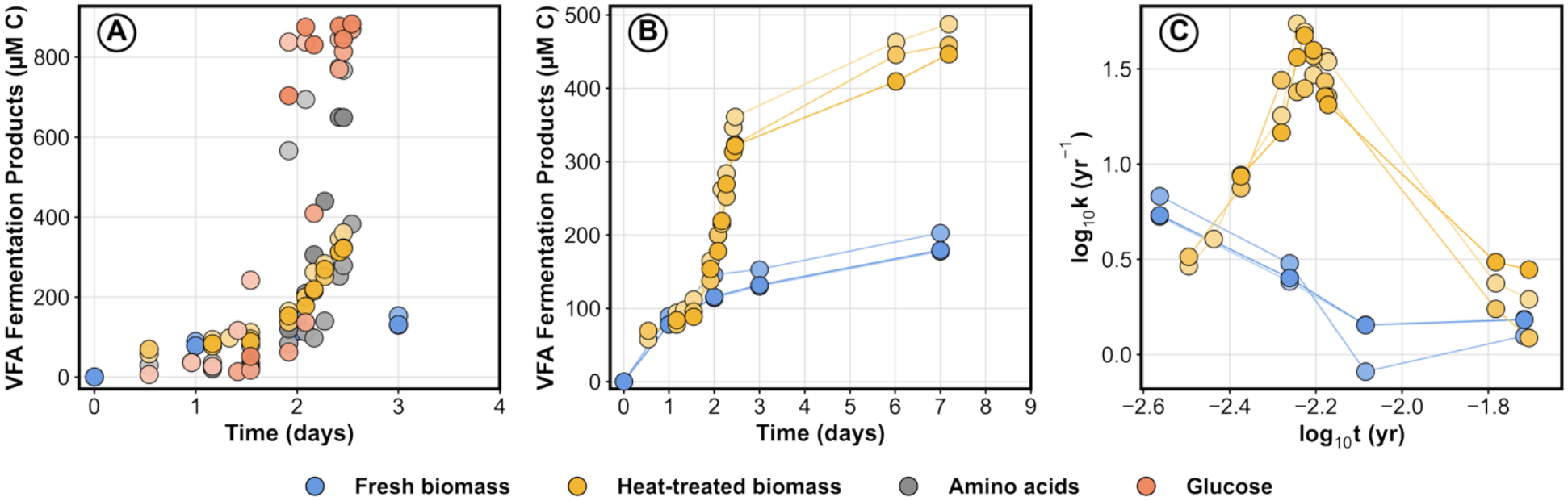
Extracellular hydrolysis governs the rate of fermentation. **(A)** Carbon-normalized concentrations of fermentation products in a microbial enrichment grown in triplicate (shading) on four different substrates including (i) intact cyanobacterial cells (blue), (ii) heat-treated, partially hydrolyzed cyanobacterial cells (yellow), (iii) Casamino acids (red), and (iv) glucose (grey). **(B)** Magnified view of only the heat-treated and intact biomass cultures. **(C)** Heat-treated cultures grown on monomers break the power-law function and exhibit exponential growth, far out pacing the enrichments fed intact biomass at early times but return to the power-law decline at later times.

To quantitatively validate this hypothesis, we developed a simplified feedback model that reproduces the scaling law of OM degradation rates considering only the increase in residual OM recalcitrance and the decline in fermentative exoenzymes with time (see SI Section 5, Fig. S10).

The amount of hydrolysable OM, *C*(*t*), decreases uniformly in the model, as governed by the gross hydrolytic flux: *H* = −*dC*/*dt*. The apparent hydrolysis coefficient, *k*_*H*_ = *H*/*C*, is exactly equivalent to the rate constants calculated from our experiments and literature data (Fig. 1B). Our proposed feedback is implemented as *k*_*H*_ = *κE*/*R*, in which hydrolysis rate increases with the active exoenzyme pool, *E*, and decreases with a nondimensional variable that tracks substrate recalcitrance, *R*. The constant of proportionality, κ, expresses the hydrolysis rate per active enzyme per year. Exoenzyme production, *F*(*H*), depends only on the hydrolysis flux. This production function encompasses the intracellular fermentation of hydrolyzed monomers, the conversion of metabolized carbon to exoenzymes, and the secretion of exoenzymes into the extracellular matrix. The negative feedback between fermentation and degradation is governed by two sensitivities. The production elasticity, *a* = *dlnF*/*dlnH*, quantifies how closely fermentative exoenzyme production (F) responds to changes in rates of macromolecular hydrolysis, while the recalcitrance elasticity, *g* = −*dlnR*/*dlnC*, quantifies how strongly chemical resistance to fermentative metabolism increases as OM is consumed. These parameters define the strength of the model’s feedback: (q):

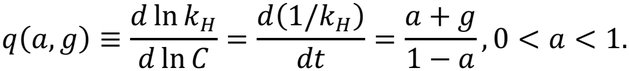

A constant value for *q* gives an exact inverse dependence of *k*_*H*_ on age (*t*) that reduces to the power-law function 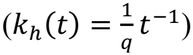 over long timescales, reproducing the power law observed in our experiments and in nature.

The minimal model therefore rationalizes our hypothesis that the sedimentary OM degradation rates are controlled by the interdependence of extracellular hydrolysis and fermentation. However, we cannot yet isolate whether changes in substrate recalcitrance (*g*), production of fermentative exoenzymes (*a*), or both influences the inverse-age power laws shared between our experiments and published field measurements (Fig. 2). These elasticity parameters may also change as sediments age or between environments, allowing for the demonstrable variability of power-law parameters across different datasets, including our own (Fig. 3, SI Text S5). To deconvolve the relative importance of these feedback mechanisms, future studies should reappraise how chemical recalcitrance specifically inhibits microbial fermentation, a metabolic state with fundamentally different physiological constraints (i.e. feasible carbon substrates) than respiration (*26*).

### An ecological framework for sedimentary organic matter degradation

Our findings enable us to synthesize a coherent framework for the controls on anoxic sedimentary OM degradation. Numerous microbial culturing experiments have shown that anaerobic terminal oxidation metabolisms are broadly limited to low molecular weight substrates, typically fermentation products (*22, 27*–*29*). Meanwhile, environmental studies have demonstrated the widespread activity of fermentative organisms in diverse anoxic environments from wetlands (*30*) to oxygen minimum zones (*31*), yet their metabolic rates remain unknown. Here, we illustrate that when fermentative communities consume complex OM, their metabolic rates decline consistently with time, recapitulating the inverse scaling law of degradation rates that has been observed for decades in natural sediments. This pattern held across taxonomically distinct communities, sampled from diverse environments and grown at different temperatures. Based on these findings, we propose that extracellular hydrolysis kinetically limits OM remineralization in sediments, and that fermentative microorganisms regulate this process through their dominant control over hydrolytic exoenzyme production. Recent metagenomic surveys support this interpretation, showing that fermentative organisms widely encode for hydrolytic exoenzymes while many terminal oxidizing groups—namely methanogens and sulfate reducers—do not (*32*). This uneven distribution of hydrolytic capacity across metabolic guilds channels the flow of carbon in anoxic sediments through fermentation, creating a bottleneck. As a result, terminal oxidation rates cannot exceed the supply of fermentation products, nor can they accelerate hydrolysis, and thereby fermentation, through exoenzyme production. The power-law dependence of OM degradation rates on sediment age therefore emerges from the activity of fermentative microorganisms and persists independently of terminal oxidation.

Our proposal differs from most previous explanations for the controls on sedimentary carbon cycling, which tend to focus on the chemical heterogeneity of OM (*18*). This approach has led to models of varying degrees of complexity that reproduce inverse-age power-law relationship of OM degradation rates with sediment age based on chemical reactivity (*33*–*37*). At the same time, models of bacterial foraging in terrestrial environments show that synthesis of exoenzymes depends on the fraction of liberated carbon that the producer captures, with exoenzyme supply and depolymerization coupled by a feedback (*38*–*40*). Our framework combines these perspectives, while incorporating the feedback between fermentation and hydrolysis as the novel mechanism slowing OM degradation and sequestering carbon over geologic time.

Physical protection of sedimentary OM through mineral association is notably absent from our framework, because our experimental design excluded minerals and their protective properties (*35, 37, 41*). As this simplified system reproduced the OM degradation dynamics observed in natural environments, mineral association is apparently not necessary for microbial fermentation to become rate-controlling or for the power-law decline of OM degradation to emerge. That said, our findings do not preclude an important role for minerals in long-term OM preservation (*41*). Such interactions may become increasingly important over geologic timescales, potentially explaining why degradation rates in some of the oldest sediments (>100,000 years) fall below those predicted by fermentation kinetics alone (Fig. 2, SI Text S5). Thus, while mineral association can enhance long-term OM preservation, we show that power-law degradation kinetics and OM accumulation arise even in its absence.

### Implications for the geochemical controls on sedimentary carbon cycling

Centering fermentation as the rate-determining step in anoxic sedimentary carbon cycling leads to a compelling biogeochemical conclusion: Degradation rates may be decoupled from the energetics of oxidation. Current biogeochemical models simplify OM degradation to its terminal oxidative reactions (*16, 17, 19, 42, 43*). These pathways compete for substrates using various alterative electron acceptors and self-organize by sediment depth according to their Gibbs energy yields, with energetically favorable pathways oxidizing organics close to the sediment-water interface (e.g., iron reduction, sulfate reduction) while lower energy pathways are relegated to deeper horizons (e.g., methanogenesis) (*19*). Thus, for decades, oxidant availability was thought to impose thermodynamic controls on the pathways and, hence, the overall pace of organic degradation (*13, 17, 19*).

Our results challenge this view. Given that fermentation does not utilize external oxidants, the rate of OM degradation may be independent of oxidant availability (other than O_2_ which suppresses fermentation). In this framing, competition among terminal oxidative pathways for fermentation products sets the classical depth-ordered redox ladder, but these pathways do not influence the overall pace of OM remineralization. It follows that introducing anaerobic oxidants should not enhance organic matter degradation. This was borne out in our experiments, where enrichments lacking terminal oxidation degraded OM at average initial rates (-7.9 ± 2.5 yr^-1^) equivalent to those of previous sedimentary incubations with ample sulfate (-8.8 yr^-1^) (*18*). In both cases, fermentation set the rate of degradation, rather than the thermodynamic favourability of oxidation. Our framework also resolves the consistency of the power law scaling across anoxic environments of vastly different geochemical conditions and its insensitivity to shifts in terminal pathways across sharp redox transitions such as the sulfate-methane transition zone (*11, 21*). If terminal oxidation governed the pace of OM degradation, redox zonation would leave imprints on the power law, but it does not. With fermentation setting the pace of degradation, however, OM degradation rates decline persistently, regardless of ambient oxidants. By explicitly resolving degradation into its microbial stages, our framework explains how the power law emerges across diverse sedimentary settings and identifies fermentation as a central, yet long under constrained, control on the fate of sedimentary OM.

## Methods

### Environmental Sampling

Environmental sediment samples were collected at the edges of a freshwater lake (Varsity Lake, 40.009889, -105.274056), a high-CO_2_ cold spring (Big Bubbling Spring, 38.865917, -110.123389), and the Gulf of Saint Lawrence (48.493972, -68.615298). Samples were stored in sterile conical tubes, filled completely and capped. Sediments were stored at 4°C before commencing the enrichment experiments. Marine surface sediments from the Fulg of Saint Lawrence were collected from aboard the R/V Coriolis II in May 2026. The sampling site was at a water depth of approximately 300 m. This region lies within the hypoxic zone, where bottom waters are persistently depleted in oxygen. Sediments were collected using a box corer, and the upper 0–5 cm were subsampled. Samples were stored at 4°C and shipped to CU Boulder where they were used to initiate enrichment cultures.

### Enrichment Culturing Conditions

All cultures were grown using the minimal, freshwater cyanobacterial fermentation (CyF) media: 1 g/L NaCl, 0.4 g/L MgCl_2_•6H_2_O, 0.1 g/L CaCl_2_, 0.5 g/L KCl, 0.47 g/L NH_4_Cl, and 4.77 g/L HEPES buffer (pH 7.1), 5 uM resazurin, trace elements (Table S1). The final pH was between 6.9 and 7.0. After autoclave sterilization, vitamins (Table S2) and a carbon source were added axenically. The media headspace was then flushed with N_2_ gas for 30 minutes and 0.12 g/L Na_2_S•9H_2_O added as both a sulfur source and as a reducing agent. Anoxia was confirmed via the resazurin color indicator. Sediments were mixed with sterile culture media at a sediment-media ratio of 1:10 (w/w). Each slurry was inoculated into CyF medium containing 0.5 g/L soluble starch and 0.5 g/L yeast extract under two conditions: room temperature (20°C) and 28°C. After 24 hours, the enrichment was transferred (1%) into a fresh vial containing CyF media with 100 mg/L PCC7002 biomass and 0.5 g/L yeast extract as carbon sources. The enrichments were allowed to grow for 2-3 days before transferring to a new bottle with the same media but less yeast extract (0.1 g/L). This was repeated, sequentially diluting the amount of yeast extract until PCC7002 biomass remained as the only carbon and phosphorus source for the microbial communities.

To ensure the communities were solely growing on biomass and to remove any residual endogenous sediments or organics, they were transferred every week for >3-months into fresh CyF media containing 50-200 mg/L biomass. Cyanobacterial biomass was added in precise concentrations by resuspending pre-weighed freeze-dried pellets in known volumes of media. Successful fermentative growth was verified by the proportional accumulation of VFAs in the media relative to the amount of added PCC7002 biomass (Fig. S5). During each transfer, the enrichments were sampled for 16S RNA sequencing. Stock enrichments were continuously maintained following this procedure, transferring them every 2-4 weeks into fresh media containing biomass.

At the onset of the long-term experiments, 0.9 mL of a stock enrichment that had been growing for >1-week was inoculated into a 120 mL serum vial containing 90 mL of CyF media and PCC7002 biomass at 100 mg cell dry weight (CDW)/L unless otherwise specified. Biomass was 50% carbon by weight, leading to a total 50 mg C/L. Vials were either placed at room temperature or 28°C on shakers (200 rpm) to ensure the cyanobacterial biomass remained in suspension. Aqueous aliquots were taken through N_2_-sparged syringes, filtered through 0.2 µm filters, and immediately frozen at -20°C in sterile microcentrifuge tubes (Nest Scientific 25 mm PES). The media volume was replaced with an equivalent volume of filtered N_2_ gas. A control bottles was monitored in parallel at 21°C to verify that fermentation only occurred when the communities were added. The control was identical to the experimental conditions, including the addition of phytoplankton biomass, but without an inoculation of fermentative microbial communities (Fig. S7). For heat treatment, the sealed serum vials were autoclaved for 15 minutes at 121°C after all post-autoclave additions had been amended, including PCC7002 biomass. When biomass was replaced with monomers, they were added at equivalent concentrations (50 mg C/L carbon). Glucose (12.5 g/L, 40% carbon) and Casamino acid (12.5 g/L, 40% carbon) stocks were filter sterilized and diluted 100-fold into the serum vials as post-autoclave additions prior to flushing with N_2_ gas.

### Cultivating Cyanobacterial Biomass

*Synechococcus sp*. PCC 7002 served as the proxy for marine organic matter and was fed to fermentative enrichment cultures as their primary carbon source, unless otherwise specified. In order to feed the enrichments without introducing exogenous microbial populations, PCC 7002 was grown and harvested axenically. It was grown in artificial seawater media (18 g/L NaCl, 2.6 g/L MgCl_2_•7H_2_O, 0.6 g/L KCl, 1 g/L NaNO_3_, 0.3 g/L CaCl_2_, 0.05 g/L KH2PO4, 2.24 g/L Tricine, 0.27 g/L NH4Cl, 10 mL/L P-II metal solution, 3 µM FeCl_3_•6H_2_O, 26 µM Na_2_EDTA•2H_2_O, and 0.1 µM vitamin B-12) at 30°C until the cultures reached a density of >1.0 OD (600 nm). The P-II metal solution contained: 2.7 mM Na_2_EDTA•2H_2_O, 18.4 mM H_3_BO_3_, 0.18 mM FeCl_3_•6H_2_O, 0.97 mM MnSO_4_•H_2_O, 0.07 mM, and ZnSO_4_•7H_2_O, CoCl_3_•6H_2_O. The cells were pelleted via centrifugation at 7,500 rpm for 10 minutes and then washed three times in CyF media before being freeze dried. As confirmed by microscopy, the cyanobacterial cells remain largely in-tact during freeze drying. The mass of each pellet (10-15 mg) was quantified by weighing the sterile microcentrifuge tubes before and after harvesting.

### Fermentation Product Quantification

VFAs produced during fermentation (acetate, propionate, formate, and butyrate) were analyzed using a Dionex ICS-6000 high-performance ion chromatograph (IC) System (Thermo Fisher Scientific) equipped with a potassium hydroxide eluent generator, suppressor, and conductivity detector. Samples were first diluted 5-fold into MilliQ water and then injected (25 µL) onto an AS11-GC guard and AS11-HC analytical columns with an eluent gradient from 1 to 50 mM KOH. Samples were calibrated against external standards of C_1_-C_4_ VFAs (1-500 µM) dissolved in CyF media. Headspace methane and CO_2_ concentrations were analyzed on a gas chromatograph (MG #5, SRI 8610C) equipped with a flame ionization detector. Methane limits of detection were <100 ppm. Methane remained below the limit of detection in all samples. For pCO_2_ measurements, the instrument was calibrated against gas standards (100 ppm to 1500 ppm pCO_2_) made from mixtures of pure CO_2_ and N_2._

### Biomass Substrate Elemental Analysis

To quantify the total organic carbon added to the experiments, the weight percent carbon of the cyanobacterial biomass was measured using an Elemental Analyzer Delta V Plus isotope ratio mass spectrometer in the CU Boulder Earth Systems Stable Isotope Lab (CUBES-SIL) Core Facility. Each batch of cultured cyanobacteria were measured independently, all falling within the range of 45-50 weight percent carbon.

### Sequencing and analysis of 16s rRNA genes

Microbial community composition of the enrichment cultures was determined by 16S rRNA gene amplicon sequencing. Over the course of the 206-day experiment, 1 mL aliquots of the enrichment cultures were sampled and filtered through 0.2 µm syringe filters (Nalgene SFCA, ThermoFisher Scientific) and immediately frozen at -70°C. Genomic DNA was extracted from the filters using a SoX DNA Isolation Kit (Metagenom Bio Life Science) according to the manufacturer’s protocol. Purified DNA extracts were submitted to the Integrated Microbiome Resource (Dalhousie University, Halifax, Canada) for library preparation and sequencing. The V4–V5 region of the 16S rRNA gene was amplified in duplicate PCR reactions using the 515F/926R primers.(*44*) The PCR reaction consisted of an initial denaturation at 98°C for 30 s followed by 25 cycles of denaturation at 98°C for 10 s, annealing at 55°C for 30 s, extension at 72 °C for 30 s, and a final extension at 72°C for 4 min 30 s. Barcoded amplicons were then purified, pooled and quantified before paired-end (2 × 300 bp) sequencing on an Illumina MiSeq i100 platform. Detailed information on these protocols can be found within Comeau et al., 2017.(*45*) Following sequencing, primers were removed from raw reads using cutadapt (v2.3).(*46*) Reads were subsequently processed through the DADA2 pipeline (v1.34)(*47*) in R (version 4.4.1). Taxonomy was assigned to the resultant amplicon sequencing variants (ASVs) using the SILVA database (v138.2)(*48*) and the naïve Bayesian classifier provided by DADA2. ASVs detected in the blank filter or classified as mitochondria, chloroplasts, or Synechococcus sp. PCC 7002 (the substrate) were manually removed. After filtering, a total of 453 ASVs (452 bacteria and 1 archaea remained), corresponding to a total of 2,863,664 reads. Differences in the microbial community composition between samples of the enrichment cultures were visualized with a PCoA on Aitchison distances (Euclidean distances of centered log-ratio-transformed abundance data) for all ASVs with at least 5 total reads using the microViz (v0.12.7), phyloseq (v1.50.0) and ggplot2 (v4.0.3) packages.(*49, 50*) The relative abundance of microbial families present above 5% in any sample were visualized with compositional taxa barplots using microViz and ggplot2.

### Rate Calculations

A detailed methodology for how rates were quantified and fitted to power law functions can be found in the SI (Section 4). Briefly, we calculated the excretion flux of fermentation products (VFAs and CO_2_) by estimating the derivative of the concentration change with time over the course of the experiment. Since the timepoints were taken at irregular intervals, we applied an irregularly-spaced central difference formula to calculate the flux of fermentation products into the media (µM/day) at a given timepoint, in which C is the total concentration (moles C/L) of fermentation products. The flux was then converted to first-order rate constant (k_i_ in yr^-1^) by normalizing it to the remaining OM, quantified as the initial total organic carbon (TOC) in the system minus carbon that had been excreted as fermentation products (C_i_).

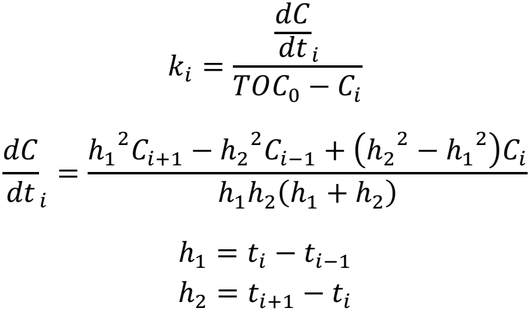

To calculate the total concentration of fermentation products at each timepoint, the VFA and CO_2_ concentration (P_j_) was multiplied by its carbon number (n_j_) and the total concentrations summed:

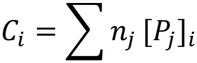

Both the concentration and rate data were independently fitted to a pure power law (k = bt^c^) and a power law including an initial age offset (Δ): k = b(Δ+t)^c^. We found that Δ ranged between 0.5 and 3 days across conditions. Thus, the equation that includes an initial age offset is approximately equivalent to the pure power law after ∼5 days of fermentation (Fig. S8). Moreover, all of the fitting protocols that we implemented found similar power law curves (c= 0.8-0.92, b = 0.033-0.067). See SI Section 4 for more details. Claude Opus 5.5 assisted with fitting TIC data to logarithmic functions and total fermentation product concentration data to the initial age power law (k = b(Δ+t)^c^). Under supervision from the authors, Claude generated refined Python scripts (Supplementary Materials) for the fitting procedure from those created by the authors. Any code generated by Claude was verified by the authors and run on a personal computer. Fitted parameters from the TIC model can be found in the Supplementary Materials spreadsheet file. Figures were generated directly from Python scripts.

### Data Compilation

To compare our results with those from previous publications, the published data from Katsev et al. (2015)(*7*), Jaussi et al. (2024)(*12*) and Beulig et al. (2018)(*12*) were digitized using a tool from a web-based plot digitizer (https://apps.automeris.io/wpd4/). Once digitized, the datasets from Beulig et al. (2018)(*11*) was converted from carbon oxidation rate (COR, mol C/cm^3^/yr) to k (yr^-1^) using the molar mass of carbon (M_C_ = 12.01 g/mol), the TOC in the sediments (∼5%) and the sediment density (ρ_sed_ = 1.6 g/cm^3^) as in Jaussi et al. (2023)(*12*):

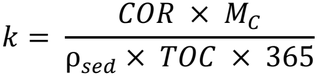

Sedimentary OM concentration data from Middelburg et al. 1998^8^,1993(*9*), and 2019(*10*) were taken from the figshare repository (https://figshare.com/s/c8d87f0827f7bcf242cd?file=41409795) published by Rothman et al. 2024(*37*). These were converted to first-order rate constants following the scripts provided in Rothman et al. 2024(*37*). Power-law regressions from all digitized datasets (Fig. 3) were taken directly from the respective studies, rather than fitting to the digitized data.

## Acknowledgements

We gratefully acknowledge André Pellerin (Université du Québec à Rimouski) for collecting marine sediment samples from the Gulf of Saint Lawrence. We acknowledge the analytical contributions of the CU Boulder Earth Systems Stable Isotope Lab (CUBES-SIL) Core Facility (RRID:SCR_019300) and GeoMicrobial Co-Culturing (GEOM) Core Facility (RRID: SCR_025034). We acknowledge use of artificial intelligence (Claude Opus 5.5) in refining Python scripts that generate the figures. These figures can be manually generated directly within the Supplementary Materials raw data files as well.

## Funding

Engines of Innovation National Aeronautics and Space Administration (NASA) Interdisciplinary Collaboration in Astrobiology (ICAR) award #80NSSC23K1357 (B.A.W.).

NASA Astrobiology Postdoctoral Program fellowship (E.P.M.).

Natural Sciences & Engineering Research Council of Canada (NSERC) grant RGPIN-2019-04228 (N.M. and A.S.).

Undergraduate Research Opportunities Program (UROP) at University of Colorado (CU) Boulder (J.A.H.).

## Author contributions

Conceptualization: EPM

Methodology: EPM, AS, BW, NM

Investigation: EPM, AS, JAH

Visualization: EPM, NM, BW, AS

Funding acquisition: EPM, BW, NM

Project administration: EPM

Supervision: EPM, BW, NM

Writing – original draft: EPM

Writing – review & editing: EPM, NM, BW, AS, JAH

## Data, code, and materials availability

All data used in the analyses for this manuscript are provided in the Supplementary Materials. 16S rRNA amplicon sequencing data has been deposited in the NCBI database (Accession Number: PRJNA1581034).

