## Supplementary Materials for "Microbial fermentation sets the pace of sedimentary organic matter degradation"


### Section 1: Metabolic inhibition from accumulating products did not demonstrably suppress fermentation rates.

The enrichment cultures employed in this study aimed to replicate the degradation dynamics occurring in natural sediments while suppressing terminal oxidative metabolisms. However, this artificial environment can have deleterious effects on hydrolysis and fermentation. One specific limitation to the batch fermentation cultures was metabolic product accumulation, which lowers the fermentative reaction’s thermodynamic favorability. In the enrichments, acetate concentrations did not accumulate appreciably (< 300 μM). While this is higher than shallow marine sediments, it is similar to concentrations found in methanogenic terrestrial wetlands and some thermally-altered marine sediments where microorganisms are active (*1–3*). However, it was crucial to ensure that fermentation was not metabolically inhibited and therefore exhibiting a phenotype that is not representative of the environment. Moreover, the possibility remained that product accumulation slowed fermentation along a power-law that coincidentally had the same parameters as sedimentary degradation rates. To disprove this hypothesis, we injected a fresh supply of 50 mg C/L of cyanobacterial biomass after 220 days. This preserves the exact chemical conditions of the cultures at the end of growth, including headspace gases and dissolved metabolites. If the cultures were dead or thermodynamically inhibited, they would either not excrete any new products or excrete them at a rate slower than what was observed at the onset of the experiment. Within 72 hours, all four communities rapidly excreted products (Figure S1A). Indeed, they exhibited the same rate of product excretion as at the beginning of the experiments and subsequently decreased their metabolic rate along the same profile as at the beginning of the experiment (Figure S1B). Thus, product accumulation cannot explain the decrease in fermentation rates with time and did not inhibit the microbial communities.

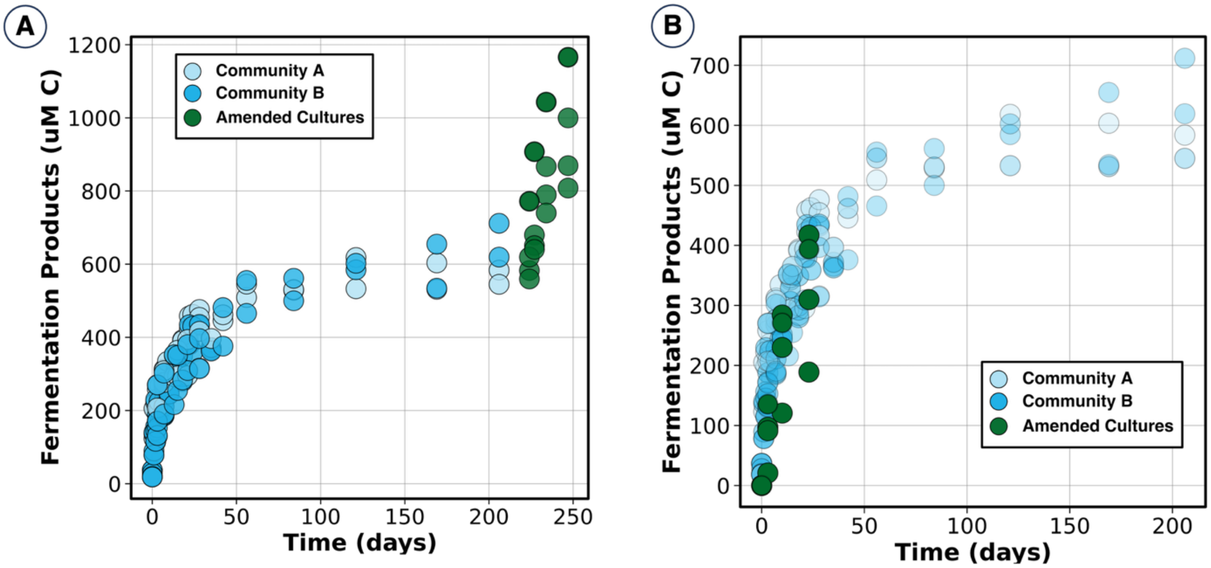


**Figure S1: Product accumulation did not metabolically inhibit fermentation.** (A) Carbon-normalized fermentation product concentrations over time in cultures that were amended with fresh phytoplankton biomass (100 mg/L) after 220 days of growth. Cultures rapidly responded to the amendment by excreting new products in the media. (B) Comparison of fermentation product concentrations at the onset of the experiments (blue) and after biomass amendment (green). Green data points were translated from 220 days to the origin for direct comparison.

### Section 2: Microbial community composition:

Throughout the long-term experiments, the taxonomic composition of microbial communities composition was tracked via 16S rRNA amplicon sequencing. These analyses revealed that all four conditions (two communities grown at two temperatures) contained taxa commonly associated with fermentation (e.g. *Bacteriodia, Bacilli*, and *Clostridia* (Figure S2). Over time, the communities were also relatively stable, maintaining the same taxa at similar relative abundances. Comparing the different communities, principal coordinates analysis (PCoA) of the 16S rRNA gene amplicon data revealed that all four conditions had statistically distinct microbial communities throughout the length of the experiment (PERMANOVA, $p < 0.001$) (Figure S3).

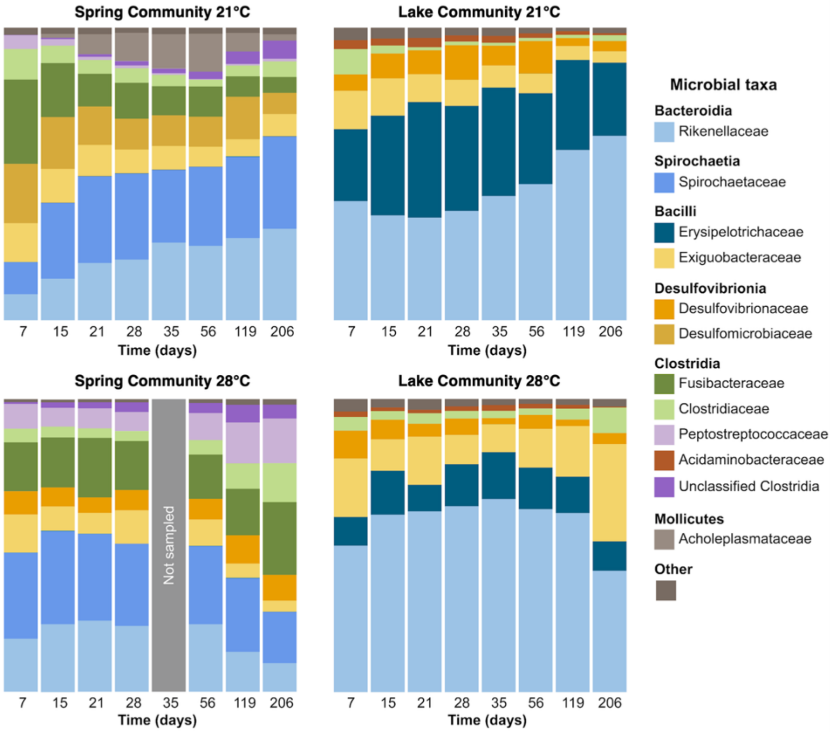


**Figure S2: Taxonomic composition of the enrichment cultures over time.** Relative abundance of microbial taxa in each enrichment culture over the 220-day experiment, determined by 16S rRNA amplicon sequencing. Panels show Communities A and B at 20°C and 28°C. Families present above 5% relative abundance in any sample are shown, with their class-level grouping in the legend. Remaining families are combined as “Other.”

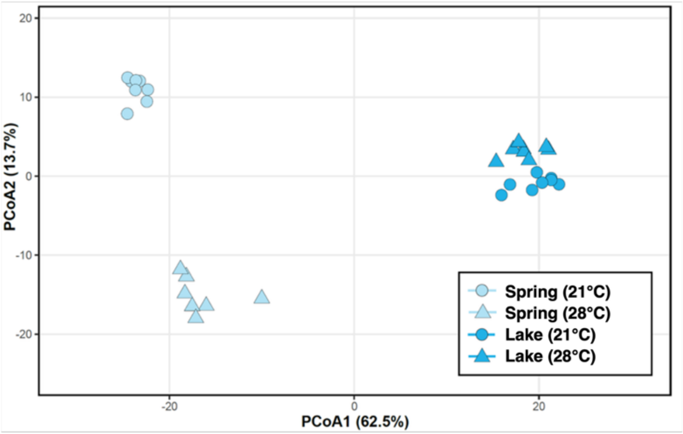


**Figure S3: Microbial communities of the enrichment cultures are distinct.** Principal coordinates analysis (PCoA) on Aitchison distances (Euclidean distances on centered log-ratio-transformed data) calculated from 16S rRNA gene amplicon data. Each point represents the microbial community structure of one of the four enrichment cultures at a given timepoint over the 220-day experiment. Samples cluster by community (A or B) and temperature rather than by time, indicating that differences among cultures exceed changes within each culture over time.

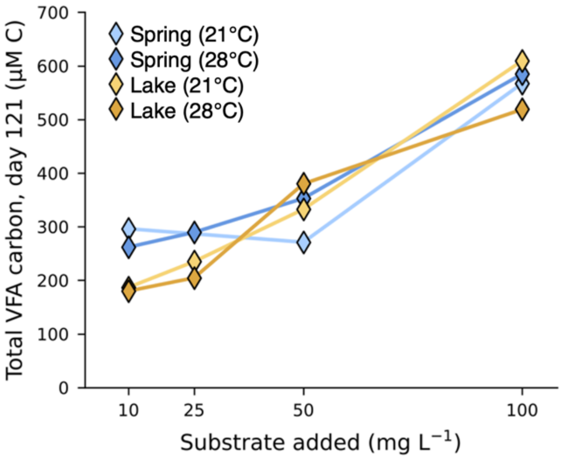


**Figure S4: Production of VFAs correlates with substrate concentration.** To confirm that the fermentative communities were converting the phytoplankton biomass into fermentation products, we increased the concentration of substrate amended to the cultures and found that the produced VFAs increased proportionally.

### Section 3: Bypassing hydrolysis breaks power-law kinetics of fermentation in all tested communities.

In the main text, we hypothesize that the coupling of hydrolysis and fermentation produces a negatively self-reinforcing feedback that slows degradation with time and causes the power-law kinetics. We test this hypothesis through high-resolution sampling showing that when Community A is grown at room temperature on pre-hydrolyzed biomass it exhibits an exponential increase in fermentation products over the first 3 days, breaking the power-law dependence on time (Figure 3). We repeated these tests under four experimental conditions (Community A and B at 20°C and 28°C) (Figure S5). All four conditions exhibit the same phenotype, rapidly releasing fermentation products and disrupting the power-law kinetics,

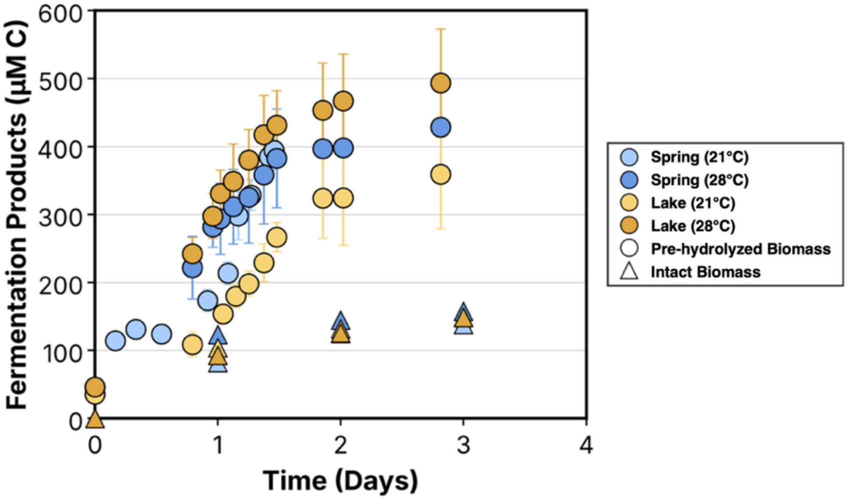


**Figure S5: Power-law kinetics are disrupted when communities are fed pre-hydrolyzed biomass.** Carbon-normalized fermentation product concentrations over time in cultures that were fed heat-treated phytoplankton biomass (100 mg/L, 110°C, 10 min) compared to those fed intact biomass. Error bars represent standard deviation of three biological replicates.

relative to cultures fed intact biomass. These results support the hypothesis that the power-law kinetics emerge from the interdependence of fermentation and hydrolysis.

### Section 4: Modelling degradation rates in the fermentative cultures

#### *S4.1: Quantifying total inorganic carbon (TIC) through time*

To compare directly with first-order degradation rates observed in natural sediments, we have to quantify the total organic carbon (TOC) that remains at each timepoint (t): $TOC_t = TOC_0 - C_t$, where $C_t$ represents the cumulative molarity of carbon (mol C/L) that had been degraded at a given time and $TOC_0$ is set at 4 mM (100 mg/L biomass at ~50% wt. carbon). $C_t$ can be represented as a combination of volatile fatty acids ($C_{VFA}$) , inorganic carbon ($C_{TIC}$) and biomass ($C_{bio}$) generated during fermentation:

$$C_t = C_{VFA} + C_{TIC} + C_{bio}.$$

Assuming that $C_{bio}$ is a negligible component of the products ($C_{VFA} + C_{TIC} >> C_{bio}$), the amount of degraded carbon is a simple sum of the VFAs and TIC produced during fermentation. VFA concentrations were collected frequently to resolve the power-law scaling of degradation rates with time, particularly at the early times of the growth (<50 days). However, measurements of $pCO_2$ could not be taken at such frequencies and were instead made via gas chromatography every ~50 days. We found that $pCO_2$ follows a decline in production rates with time that mirrors what we observed in the VFAs alone (Figure S6, Figure 2 main text)

Dissolved inorganic carbon was quantified using the measured pCO2 at each timepoint at the measured pH 6.9 and then solving for the TIC speciation. All carbon pools were converted to mol C/L.

$$C_{TIC} = CO_2(g) + CO_2(aq) + [HCO_3] + [CO_3^{2-}]$$

$$CO_2(g) = \frac{pCO2V_g}{RT} \times \frac{1}{V_l}$$

$$CO_2(aq) = pCO_2 \times K_H$$

$$[HCO_3] = CO_{2(aq)} \times 10^{pH-pK_1}$$

$$[CO_3^{2-}] = CO_2(aq) \times 10^{2pH-pK_1-pK_2}$$

Where $pK_1$ and $pK_2$ are set to the ambient temperature (T) in the incubation, as the injections were made immediately after taking the bottles out of the incubators:

$$pK_1 = 17052/T + 215.21logT - 0.12675T - 545.56$$

$$pK_2 = 2902.39/T + 0.02379T - 6.498$$

$$logK_H = 108.3865 + 0.01985T - 6919.53/T - 40.45154logT + 669365/T^2$$

To interpolate between TIC measurement timepoints, we modelled TIC concentration with time as a logarithmic function $C_{TIC} = \mathrm{r} \times ln(1 + t/\tau)$, where r and $\tau$ are fitted parameters (Fig S6). The mean of replicate (n=3-8) bottles for each condition were used to fit the logarithmic functions. An interpolated $C_{TIC}$ was then calculated at each time point with a corresponding $C_{VFA}$ measurement.

To calculate TIC in Experiment 1, which did not have TIC directly measured, we used the corresponding functions from each condition fitted to data from Experiment 2. To calculate TIC in the marine community experiments, grown at 21°C, we assumed that the TIC vs. time model matched those from the 21°C conditions for the spring and lake communities. We fitted all of the 21°C lake and sediment data to produce the marine 21°C fit. While these assumptions influence the calculated $C_{TIC}$ over time, it does not impact the overarching conclusions of our study. The measured $C_{TIC}$:$C_{VFA}$ stoichiometry was between 0.3 and 0.7 across conditions, meaning that most carbon produced by the fermentative cultures took the form of VFAs. As a result, the calculated fermentation rates ($yr^{-1}$) and fitted power law functions were not significantly impacted by the inclusion of $C_{TIC}$ (Figure S7-9).

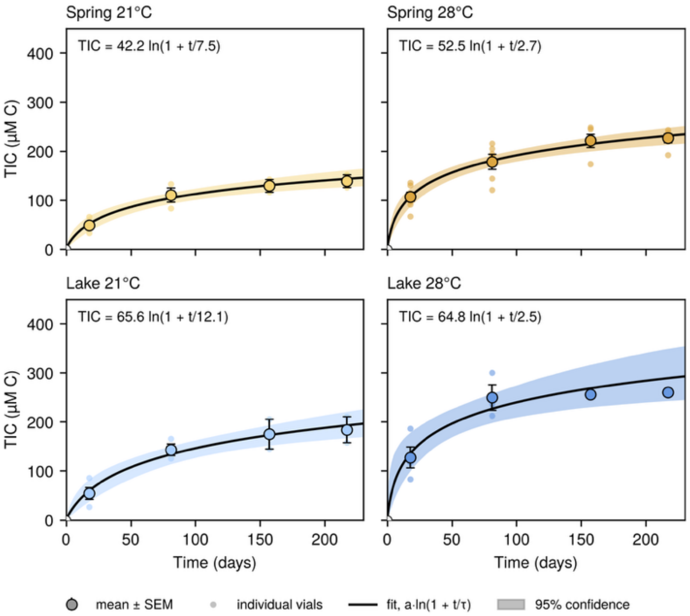


**Figure S6: The production of total inorganic carbon (TIC) slows over long-term experiments.** TIC concentrations calculated from $pCO_2$ measurements taken over 200 days during Experiment 2 in replicate bottles (small markers). Large data points with error bars represent averages across bottles and the standard error. Solid lines represent the logarithmic function fitted to the means. Error envelopes represent 95% confidence intervals from Monte Carlo simulation of uncertainties (n=10,000)

#### *S4.2: Estimating uncertainty of $C_t$ values*

To characterize the uncertainty of $C_{TIC}$ with time, we use Monte Carlo simulations to resample the TIC datasets (n = 10,000), using the standard deviation of [$C_{TIC}$] across biological replicates, creating 10,000 pairs of fitted a and $\tau$ values. The uncertainty on $C_{VFA}$ were the standard deviation bottle replicates, resampled for each of the simulations and added to the corresponding $C_{TIC}$ at each timepoint to a set of 10,000 $C_t$ vs. time datasets.

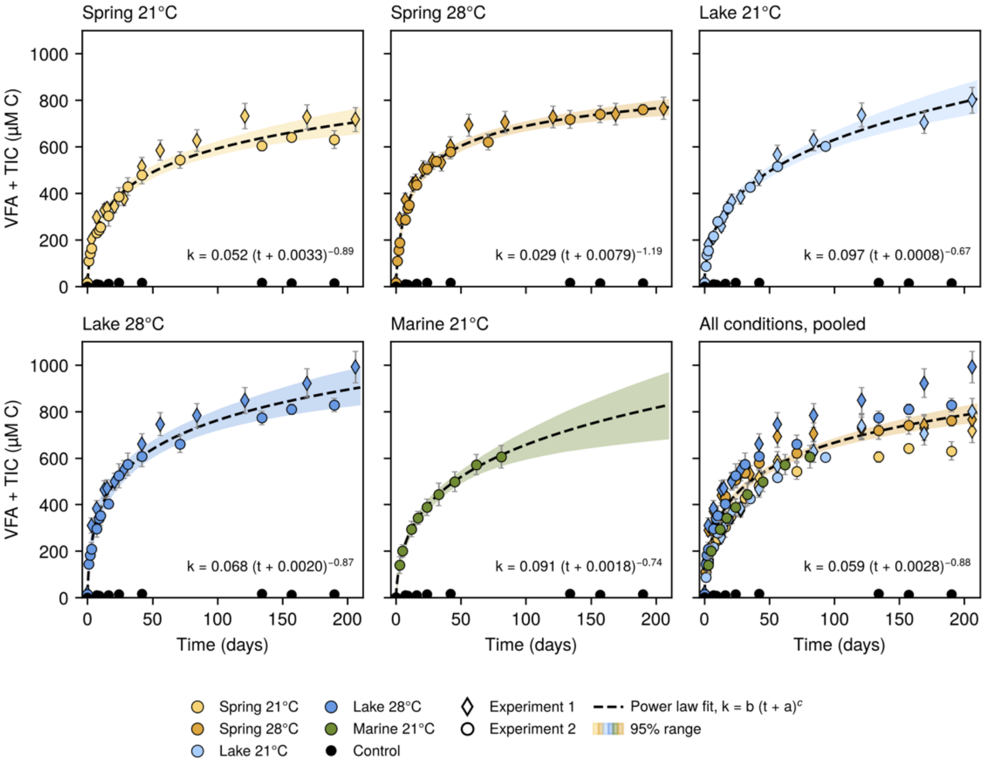



**Figure S7: Total fermentation products over time in all experiments.** The sum of VFA and TIC concentrations over 200 day experiments. TIC from Experiment 2 was applied to Experiment 1 and Marine 21°C data, which did not have corresponding direct measurements. Control bottles were filled with the same anoxic media, headspace, and phytoplankton biomass without any added fermentative community (black cirlces). Fitted power laws are represented as dashed lines with a 95% confidence interval from Monte Carlo simulations (n=10,000) represented as colored error envelopes.

#### *S4.3 Fitting power-law functions to the experimental data*

##### *S4.3.1: Fitting directly to total fermentation product concentration data*

For each of the Monte Carlo simulations, we fit a power function directly onto the concentration data by integrating it with time: $k(t) = b \times (t + \Delta)^c$, where

$\Delta$ is a free parameter that represents the initial age of organic matter (See Section S5). Incorporating $\Delta$ allows the model to approach t ~0. The rate of fermentation was assumed to be first-order with respect to the remaining concentration of organic matter:

$$\frac{dC}{dt} = k(t) \times TOC_t$$

The equation for C(t) can then be solved:

$$C(t) = TOC_0 - (TOC_t - C_0) \times e^{\frac{-b}{c+1} \times \left((t+\Delta)^{c+1} - \Delta^{c+1}\right)}$$

$TOC_0$ = 4000 µM and $C_0$ = 20 µM, which incorporates the blank in VFA measurements. The power-law fitted to the actual experimental data is plotted in Figure S7 as the dashed lines with the 95% confidence intervals plotted as the colored error envelopes. Fitted values for the initial age ($\Delta$) fell between 0.5 and 3 days across the experimental conditions. Given the low value of *a*, the two power law functions are approximately equivalent after ~5 days (Figure S8).

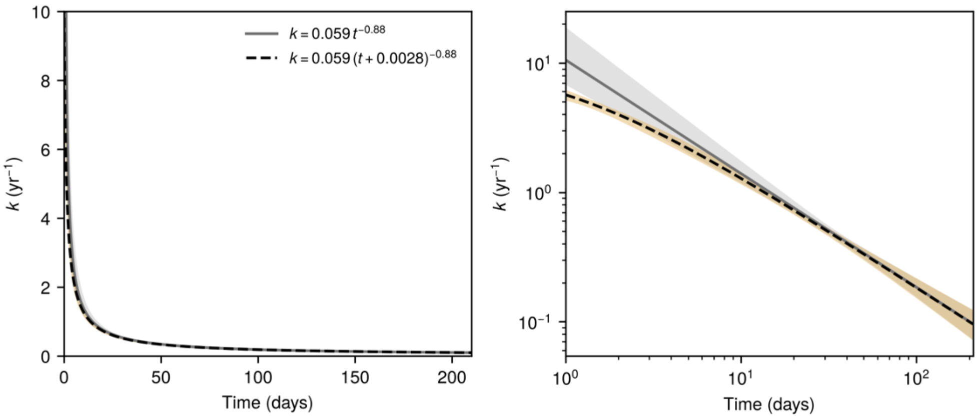


**Figure S8: Comparison of power-law functions:** The predicted rate constant based on the power law fitted to all experimental data, $k = 0.064(t+0.0027)^{-0.86}$, over 200 days (solid line). Plotted on both linear (left) and log (right) scales for clarity. After ~5 days, this function can be approximated as the pure power law, $k = 0.064t^{-0.86}$. We can therefore directly compare the exponent and leading coefficient of the power law to environmental data. Shaded region represents the uncertainty on the predictions based on Monte Carlo simulations of uncertainty (n = 10,000).

#### *S4.3.2: Fitting to calculated first-order rate constants*

We also fit the data to a pure power law ($k = bt^c$) by first converting the concentration data to first-order rate constants (Figure S9). For each Monte Carlo simulation, used an uneven three-point centered difference:

$$k_i = \frac{\frac{dC}{dt}_i}{TOC_0 - C_i}$$

$$\frac{dC}{dt}_i = \frac{{h_1}^2 C_{i+1} - {h_2}^2 C_{i-1} + \left({h_2}^2 - {h_1}^2\right) C_i}{h_1 h_2 (h_1 + h_2)}$$

$$h_1 = t_i - t_{i-1}$$

$$h_2 = t_{i+1} - t_i$$

To incorporate the first days of the experiment, we calculated the first timepoint’s rate constant as a simple change concentration over time:

$$k_{t1} = \frac{C_1 - C_0}{t_1 - t_0} \times \frac{1}{TOC_0 - C_1}$$

The resulting dataset of rate constants with time is then plotted on log scales and a linear regression is fit to the data:

$$log(k) = c \times log(t) + log(b)$$

To estimate how the models of TIC and fitting protocol may have biased our results, we tried all variations of the data analysis. We fit both $k = bt^c$ and $k = b(t+\Delta)^c$ to the total fermentation product data (VFA + TIC) and the VFA data alone (Figure S9) and found that the conclusions of our study were supported by every method for fitting the experimental data. In each case, the power law closely fit our experimental data ($R^2$ = 0.78-0.91) and the fitted parameters of the power law match those from environmental datasets (c=0.8-0.92, b = 0.033-0.067). In Figure 2 of the main text, the power law with an initial age offset is used (dashed black line, Figure S9).

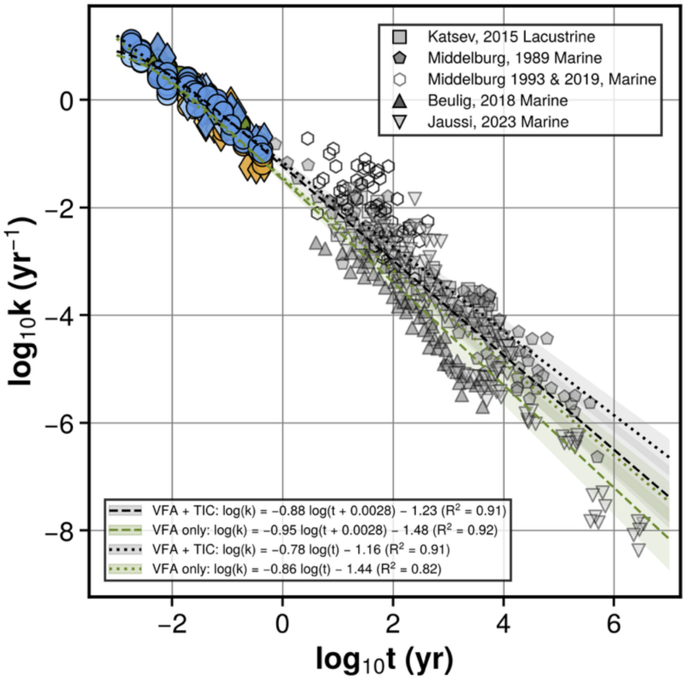


**Figure S9: All methods for fitting the experimental data to power-law functions result in regressions that overlap strongly with environmental datasets.** Black and green lines represent fits to VFA concentrations only and the sum of VFA and TIC concentrations, respectively. Dashed lines represent regressions using the power law function including an initial age parameter ($\Delta$), while dotted lines represent regressions using a pure power law. Shaded regions represent 95% CI on the regression from Monte Carlo simulations of extrapolated measurement uncertainty (n=10,000).

### Section 5: Minimal model of fermentative hydrolysis during OM degradation.

#### *S5.1: Purpose and scope*

The main text reports that fermentation rates of anoxic enrichment cultures degrading intact phytoplankton biomass decline as a power law of time, similar to organic carbon degradation rates in sediments (*4*, *5*), and that the power-law decline is broken when hydrolysis is bypassed. The decline results from a proposed coupling between exoenzyme production by fermenters and the hydrolysis flux they receive, together with a rise in the recalcitrance of the remaining material. Here we present a minimal model of that coupling. The purpose of this derivation is limited: we show that the proposed feedback is sufficient to produce an inverse-age rate law, and that the parameters of that rate law have mechanistic meaning. The model is not fitted to the experiments or to field data, and it is not used to infer parameter values that characterize organic matter degradation in anoxic settings.

The three primary results of this derivation are (Section S5.4):

(1) the feedback produces the rate law $k = 1/[q(\Delta + t)]$;

(2) its amplitude is set by two elasticities, $q = (a + g)/(1 - a)$, where $a$ measures how strongly exoenzyme production follows the hydrolysis flux and $g$ how strongly recalcitrance rises as carbon is consumed;

(3) the age offset $\Delta = 1/[q\,k(0)]$ is set by enzyme production, enzyme decay and the recalcitrance of the material at the start of the degradative process.

Section S5.5 relates the result to published forms of the age law and discusses potential implications of fitted age exponents different from 1. Section S5.6 describes what the model does not constrain and discusses potential new measurements that could validate the model.

### *S5.2: Notation*

Table S1: Symbol definitions. Concentrations are per unit volume of culture or sediment; time is in years.

| **Symbol** | **Meaning** | **Units** |
| --- | --- | --- |
| $C$ | Hydrolyzable organic matter in carbon equivalents | mol C $L^{-1}$ |
| $H$ | Hydrolysis flux, $H = kC$ | mol C $L^{-1}$ $yr^{-1}$ |
| $k$ | First-order hydrolysis rate coefficient, $k = H/C$ | $yr^{-1}$ |
| $E$ | Active exoenzyme concentration | enzyme $L^{-1}$ |
| $F(H)$ | Exoenzyme production rate by fermenters | enzyme $L^{-1}$ $yr^{-1}$ |
| $\delta$ | First-order exoenzyme loss rate[a] | $yr^{-1}$ |
| $R(C)$ | Recalcitrance of the remaining organic matter | dimensionless |
| $\kappa$ | Hydrolytic activity per unit enzyme at $R = 1$[a] | L $enzyme^{-1}$ $yr^{-1}$ |
| $a$ | Production elasticity[b], $a = d\ln F/d\ln H$ | dimensionless |
| $g$ | Recalcitrance elasticity, $g = -d\ln R/d\ln C$ | dimensionless |
| $q$ | Depletion sensitivity, $q = d\ln k/d\ln C$ | dimensionless |
| $\Delta$ | Age offset (apparent initial age) | yr |
| $b$, $c$ | Amplitude and exponent of a fitted rate law $k = b(\Delta + t)^{-c}$ | $yr^{c-1}$; dimensionless |
| $t_0$; subscript 0 | Reference time; values at $t_0$ | — |

[a] Assumed constant.

[b] An elasticity is the fractional change in one quantity per fractional change in another. For positive $Y$ and $X$, $\varepsilon_{Y,X} = d\ln Y/d\ln X = (dY/Y)/(dX/X)$ such that a 1% change in $X$ changes $Y$ by approximately $\varepsilon_{Y,X}$%. Here $a = \varepsilon_{F,H}$, $g = -\varepsilon_{R,C}$ (the sign makes $g > 0$ when recalcitrance rises as carbon is consumed) and $q = \varepsilon_{k,C}$.

### *S5.3: Model and assumptions*

#### *S5.3.1: Equations*

For a closed batch of hydrolysable organic matter,

$$\frac{dC}{dt} = -H, \qquad H = kC, \qquad k = \frac{\kappa E}{R(C)}, \qquad \text{(S1)}$$

$$\frac{dE}{dt} = F(H) - \delta E. \qquad \text{(S2)}$$

Hydrolysis is first order in enzyme and in substrate such that at a given recalcitrance, doubling either the enzyme concentration or the remaining hydrolyzable carbon doubles the hydrolysis flux. Recalcitrance $R$ is the factor by which the remaining material resists hydrolysis relative to a fully accessible, intrinsically labile substrate; at a given enzyme concentration, $k$ is smaller by the factor $R$ (assumption A4). Two feedbacks act on $k$ as carbon is consumed. Through the enzyme dependence, a lower flux gives less enzyme, which lowers $k$ and the flux further. Through recalcitrance, consumption leaves material that is harder to hydrolyze. Both feedbacks slow hydrolysis.

#### *S5.3.2: Assumptions*

**(A1) Hydrolysis is performed in a closed batch system.** No carbon enters or leaves except by hydrolysis, and the organic matter is not mixed with organic matter of other ages. A batch culture fed once satisfies this assumption. A sediment approximately satisfies it once it is buried beneath the bioturbated zone.

**(A2) Hydrolysis throttles degradation, and fermenters set its rate.** The experiments reported in the main text show that monomers are fermented as fast as they are released, so carbon passes through fermentation at the rate at which it is hydrolyzed. The rate of hydrolysis is nevertheless set by the fermenters, because they produce the exoenzymes that perform hydrolysis (A3) (*4*).

**(A3) Exoenzyme production is proportional to carbon flux through fermentation.** Fermenters assimilate a fraction of the hydrolysate into biomass and invest part of it in exoenzymes (Figure S10). The model assumes that this production depends only on the hydrolysis flux, $F = F(H)$ and total biomass production follows the residual flux not used for exoenzyme production. Microbial communities regulate exoenzyme production in response to the supply of substrates and their hydrolysis products (*5*).

**(A4) Recalcitrance depends on the remaining carbon.** $R = R(C)$ is defined by the rate law of Eq. (S1),

$$R = \frac{\kappa E}{k}, \qquad \text{(S3)}$$

as the ratio of the rate coefficient that the enzyme pool would achieve on a fully accessible, intrinsically labile reference substrate, such as a dissolved polysaccharide of the kind used in extracellular hydrolysis assays (*5*), to the actual rate coefficient operating on the remaining organic matter. Because the reference substrate is chosen to be the most labile material, $R \geq 1$. $R$ lumps chemical resistance (bond variability, structural hindrance) and physical resistance (sorption and occlusion in sediments). While mineral protection is not required by this assumption, it is covered by it.

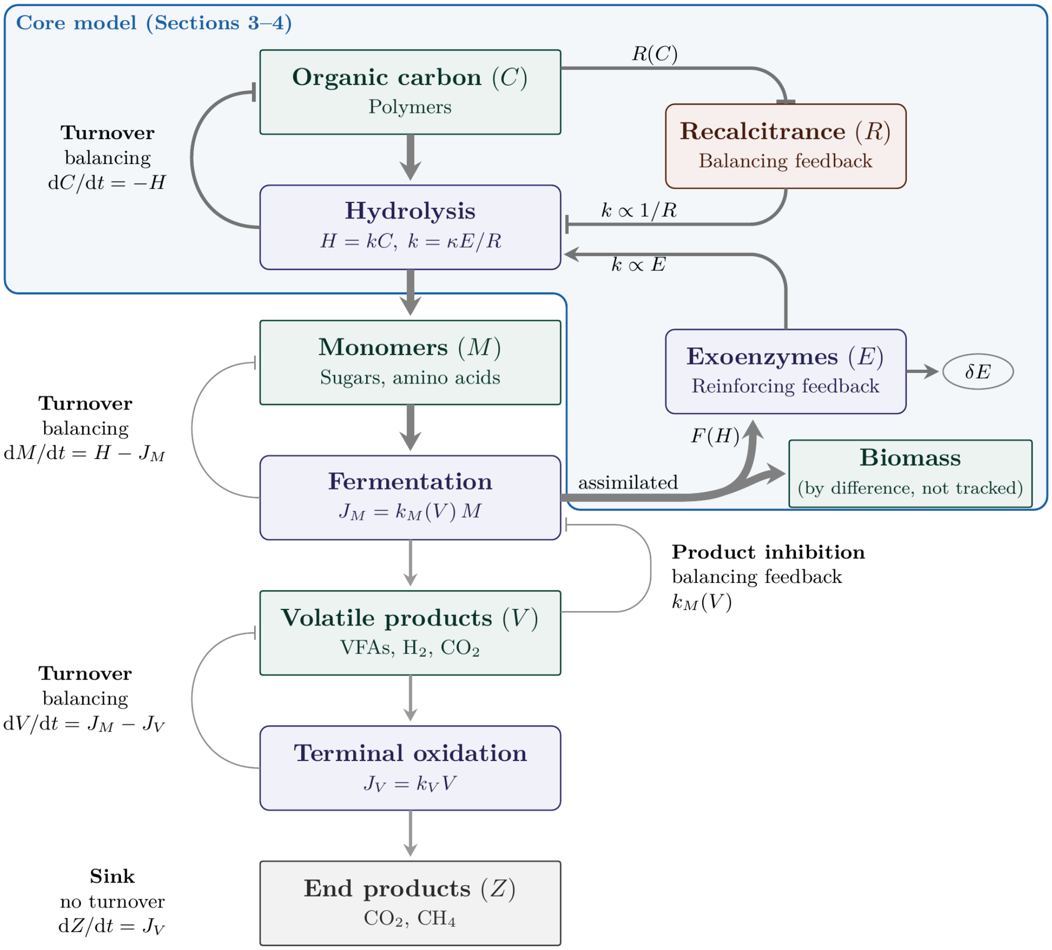


**Figure S10: Stock-and-flow structure of the minimal model.** Rectangles are carbon stocks (organic carbon $C$, monomers $M$, volatile products $V$, end products $Z$) and the processes that connect them; thick arrows are carbon flows. Thin links show causal couplings: an arrowhead means that more of the source gives more of the target, a bar that more gives less. Left: each process drains the stock above it (turnover; balancing loops that set pool sizes and delays); $Z$ is a sink. Right: the feedbacks that act on the hydrolysis rate coefficient $k = \kappa E/R$, namely rising recalcitrance as carbon is consumed (balancing; elasticity $g$) and exoenzyme production by fermenters (reinforcing; elasticity $a$). At fermentation the carbon flow splits: most passes to volatile products, and a fraction is assimilated; the assimilated carbon divides between biomass and exoenzymes, produced at the rate $F(H)$ (assumption A3). Exoenzymes are lost at the rate $\delta E$. Product inhibition of fermentation, $k_M(V)$, marks where it would enter; it is not analysed here. Shaded region: the part of the system analysed for the inverse-age law (Sections S5.3–S5.4); arrows that originate in it are drawn heavier than those outside it. Within it, $M$ is not resolved: monomers are fermented as fast as they are released (assumption A2).

#### *S5.3.3: Exoenzyme levels and hydrolysis rate law dependence*

Algebraic closure defines exoenzyme levels. When the time the exoenzyme pool takes to return to a steady-state value after a change in flux is short compared with the time over which $k$ changes, the exoenzyme pool is held at the balance of production and loss, or

$$E = \frac{F(H)}{\delta}. \qquad \text{(S4)}$$

In general, hydrolysis rate depends directly on exoenzyme production and inversely on recalcitrance. Substituting Eq. (S4) into $k = \kappa E/R$ (Eq. S1),

$$k = \frac{\kappa}{R(C)} \cdot \frac{F(H)}{\delta} = \frac{\kappa F(H)}{\delta R(C)}. \qquad \text{(S5)}$$

At the reference time $t_0$, $E_0 = F_0/\delta$, and the rate law gives $k_0 = \kappa E_0/R_0 = \kappa F_0/(\delta R_0)$. Dividing Eq. (S5) by this quantity,

$$\frac{k}{k_0} = \frac{\kappa F/(\delta R)}{\kappa F_0/(\delta R_0)} = \frac{F}{F_0} \frac{R_0}{R}, \qquad \text{(S6)}$$

where $\kappa$ and $\delta$ cancel because they are constant.

### *S5.4: Derivation of the inverse-age rate law*

#### *S5.4.1: Definition of the depletion sensitivity $q$*

The depletion sensitivity is the elasticity of the rate coefficient with respect to the remaining hydrolyzable carbon,

$$q \equiv \frac{d\ln(k/k_0)}{d\ln(C/C_0)}. \qquad \text{(S7)}$$

The reference values $k_0$ and $C_0$ make the arguments of the logarithms dimensionless. Because they are constants, their logarithms have zero differential. Therefore,

$$d\ln\frac{k}{k_0} = d\ln k - d\ln k_0 = d\ln k - 0 = \frac{dk}{k},$$

$$d\ln\frac{C}{C_0} = d\ln C - d\ln C_0 = d\ln C - 0 = \frac{dC}{C},$$

and dividing the first line by the second,

$$q = \frac{dk/k}{dC/C} = \frac{C}{k}\frac{dk}{dC}.$$

If $q = 0$ then $dk/dC = 0$, so $k$ is constant and decay is first order. However, $q > 0$ means that $k$ falls as carbon is consumed.

#### *S5.4.2: Analytical solutions of the minimal model for constant elasticities*

**Constant elasticities define constitutive relationships.** By the definition of $a$ (Table S1), $d\ln(F/F_0) = a\, d\ln(H/H_0)$. For constant $a$, integrating from the reference flux $H_0$ to $H$ provides the constitutive relationship between hydrolysis flux and exoenzyme production as:

$$\ln\frac{F}{F_0} = \int_{H_0}^{H} a\, \frac{dH'}{H'} = a\,(\ln H - \ln H_0) = a\ln\frac{H}{H_0},$$

$$\frac{F}{F_0} = \left(\frac{H}{H_0}\right)^{a}. \qquad \text{(S8)}$$

Similarly, by the definition of $g$, $d\ln(R/R_0) = -g\, d\ln(C/C_0)$ and, for constant $g$, integrating from $C_0$ to $C$ provides the constitutive relationship between recalcitrance and hydrolyzable organic carbon as:

$$\ln\frac{R}{R_0} = -\int_{C_0}^{C} g\, \frac{dC'}{C'} = -g\,(\ln C - \ln C_0) = -g\ln\frac{C}{C_0},$$

$$\frac{R}{R_0} = \left(\frac{C}{C_0}\right)^{-g}. \qquad \text{(S9)}$$

Both elasticities are taken to be non-negative so production falls as the flux falls ($a \geq 0$, with $a = 0$ for constant production), and recalcitrance rises as carbon is consumed ($g \geq 0$, with $g = 0$ for constant recalcitrance).

**Step 1: Express the rate coefficient as a function of hydrolyzable carbon.** The flux is $H = kC$, so $H/H_0 = (kC)/(k_0C_0) = (k/k_0)(C/C_0)$. Substituting Eqs. (S8) and (S9) into Eq. (S6), and using $R_0/R = (C/C_0)^g$,

$$\frac{k}{k_0} = \frac{F}{F_0}\frac{R_0}{R} = \left(\frac{H}{H_0}\right)^{a}\left(\frac{C}{C_0}\right)^{g} = \left[\frac{k}{k_0}\frac{C}{C_0}\right]^{a}\left(\frac{C}{C_0}\right)^{g} = \left(\frac{k}{k_0}\right)^{a}\left(\frac{C}{C_0}\right)^{a}\left(\frac{C}{C_0}\right)^{g} = \left(\frac{k}{k_0}\right)^{a}\left(\frac{C}{C_0}\right)^{a+g}.$$

Dividing both sides by $(k/k_0)^a$,

$$\left(\frac{k}{k_0}\right)^{1-a} = \left(\frac{C}{C_0}\right)^{a+g}.$$

For $a \neq 1$, raising both sides to the power $1/(1-a)$,

$$\frac{k}{k_0} = \left(\frac{C}{C_0}\right)^{(a+g)/(1-a)}.$$

Taking logarithms, $\ln(k/k_0) = [(a+g)/(1-a)]\ln(C/C_0)$; differentiating with respect to $\ln(C/C_0)$ and comparing with Eq. (S7),

$$q = \frac{d\ln(k/k_0)}{d\ln(C/C_0)} = \frac{a+g}{1-a}, \quad \text{so} \quad \frac{k}{k_0} = \left(\frac{C}{C_0}\right)^{q}. \qquad \text{(S10)}$$

For $0 \leq a < 1$ and $g \geq 0$, the numerator is non-negative and the denominator positive, so $q \geq 0$. The model of an aging pool therefore requires $0 \leq a < 1$.

**Step 2: The depletion sensitivity $q$ tracks the growth of hydrolysis turnover time.** Dividing the carbon balance $dC/dt = -kC$ (Eq. S1) by $C$,

$$\frac{d\ln C}{dt} = \frac{1}{C}\frac{dC}{dt} = -\frac{kC}{C} = -k. \qquad \text{(S11)}$$

Taking logarithms of Eq. (S10), $\ln k = \ln k_0 + q\ln C - q\ln C_0$. Differentiating with respect to time at constant $q$, $k_0$ and $C_0$, and using Eq. (S11),

$$\frac{d\ln k}{dt} = q\,\frac{d\ln C}{dt} = -qk,$$

$$\frac{dk}{dt} = k\,\frac{d\ln k}{dt} = k\,(-qk) = -qk^2,$$

$$\frac{d}{dt}\left(\frac{1}{k}\right) = -\frac{1}{k^2}\frac{dk}{dt} = -\frac{1}{k^2}(-qk^2) = q. \qquad \text{(S12)}$$

The turnover time $1/k$ grows by $q$ per unit time.

**Step 3: The hydrolysis rate coefficient is an inverse function of age.** For constant $q$, integrating Eq. (S12) over an age duration of $t_0$ to $t$ with $s$ as the integration variable,

$$\frac{1}{k(t)} - \frac{1}{k_0} = \int_{t_0}^{t} q\;ds = q\,(t - t_0),$$

$$\frac{1}{k(t)} = \frac{1}{k_0} + q\,(t - t_0) = \frac{1 + q\,k_0(t - t_0)}{k_0}. \qquad \text{(S13)}$$

$$k(t) = \frac{k_0}{1 + q\,k_0(t - t_0)}. \qquad \text{(S14)}$$

**Result (1). The feedback produces an inverse-age rate law for hydrolysis with an amplitude of $1/q$.**

**Step 4: An age offset is present within the inverse-age rate law.** Defining $t_0 = 0$ at the start of degradation and writing $k(0)$ for $k_0$ (where $k(0)$ is the value of the rate law extrapolated back to $t = 0$, not the measured initial rate), the second line of Eq. (S13) becomes

$$\frac{1}{k(t)} = \frac{1}{k(0)} + q\,t.$$

Factoring out $q$,

$$\frac{1}{k(t)} = q\left[\frac{1}{q\,k(0)} + t\right].$$

Defining $\Delta \equiv 1/[q\,k(0)]$, $1/k(t) = q(\Delta + t)$, and taking the reciprocal,

$$\Delta \equiv \frac{1}{q\,k(0)}\,, \qquad k(t) = \frac{1}{q(\Delta + t)}\,, \qquad q = \frac{a+g}{1-a}. \qquad \text{(S15)}$$

**Result (2). The amplitude of the inverse-age relationship is set by the two elasticities, $a$ and $g$, through the depletion sensitivity $q$.** For $t \ll \Delta$, $\Delta + t \simeq \Delta$, so $k \simeq 1/(q\Delta) = k(0)$ and decay is close to first order. For $t \gg \Delta$, $\Delta + t \simeq t$, so $k \simeq 1/(qt)$.

**Step 5: The age offset can be expressed in terms of model parameters.** At $t = 0$, the rate law gives $k(0) = \kappa E(0)/R(0)$ and the algebraic closure defines an exoenzyme pool at $t_0 = 0$ of $E(0) = F(H(0))/\delta$. Substituting the second expression into the first,

$$k(0) = \frac{\kappa\,F(H(0))}{\delta\,R(0)}.$$

Substituting this ratio into $\Delta = 1/[q\,k(0)]$,

$$\Delta = \frac{1}{q} \cdot \frac{1}{k(0)} = \frac{1}{q} \cdot \frac{\delta\,R(0)}{\kappa\,F(H(0))},$$

and using $1/q = (1-a)/(a+g)$ from Eq. (S10),

$$\Delta = \frac{1-a}{a+g} \cdot \frac{\delta\,R(0)}{\kappa\,F(H(0))} \qquad \text{(S16)}$$

**Result (3). The age offset is proportional to the amplitude of the inverse age rate law, $1/q$, multiplied by initial turnover time, $1/k(0)$.** Organic matter that is initially degraded in an environment with little enzyme production relative to enzyme loss, in contact with an initially less intrinsically active exoenzyme pool, or with high initial recalcitrance has a large initial turnover time and a long age offset. The age offset corresponds to the apparent initial age of (*6*)and the age lag of (*7*).

**The memory of initial condition is lost as hydrolysis proceeds.** With $t_0 = 0$, Eq. (S14) reads $k(t) = k(0)/[1 + q\,k(0)t]$. Once $q\,k(0)t \gg 1$, the 1 in the denominator is negligible and

$$k(t) \simeq \frac{k(0)}{q\,k(0)\,t} = \frac{1}{qt}.$$

By Step 5, the enzyme activity $\kappa$, the enzyme loss rate $\delta$, the magnitude of enzyme production and the initial recalcitrance enter only through $k(0)$, and therefore only through $\Delta$. At $t \gg \Delta$ they drop out. If fermentative communities that differ in composition or environmental setting, and in these initial properties share common values for $a$ and $g$, their degradation rates will converge on the global curve once $t \gg \Delta$.

### *S5.5: Relation of the minimal model to previous inverse-age rate laws*

#### *S5.5.1: Published forms of inverse-age rate laws can be mapped onto the results of the minimal model*

At least four published forms have the mathematical structure of Eq. (S15):

(i) the empirical power law of (*6*), $k = A/(\Delta + t)^m$;

(ii) the gamma reactive continuum of (*8*), $k = \nu/(\Delta + t)$;

(iii) diffusion-limited protection of (*9*), approximately $k = \beta/t$;

(iv) record statistics with energy limitation of (*10*), $k = \alpha/t$.

For $m = 1$, comparing each previous rate law term by term with $k = 1/[q(\Delta + t)]$,

(i) with $m = 1$, $A/(\Delta + t) = 1/[q(\Delta + t)]$; multiplying both sides by $\Delta + t$, $A = 1/q$;

(ii) $\nu/(\Delta + t) = 1/[q(\Delta + t)]$; multiplying by $\Delta + t$, $\nu = 1/q$;

(iii) with $\Delta = 0$, $\beta/t = 1/(qt)$; multiplying by $t$, $\beta = 1/q$;

(iv) with $\Delta = 0$, $\alpha/t = 1/(qt)$; multiplying by $t$, $\alpha = 1/q$.

Hence

$$A = \nu = \beta = \alpha = \frac{1}{q}. \qquad \text{(S17)}$$

While the forms agree in structure, they differ in their interpretation of what sets the amplitude. In the first case, $A$ and $m$ are empirical, from a regression of compiled rate coefficients against age (*6*). In the gamma continuum, $\nu$ is the shape parameter of a gamma distribution of intrinsic reactivities (*8*). In diffusion-limited protection, $\beta \approx 0.2$ follows from a reaction–diffusion model in which organic matter differs only in its accessibility to degradation, not in its intrinsic reactivity(*9*). In record statistics, $\alpha$ is fixed by the statistics of extreme values: $\alpha = e^{-\gamma}/2$ before an energy-limitation transition and $\alpha = e^{-\gamma}$ after it, where $\gamma = 0.5772$ is the Euler–Mascheroni constant (*10*). In Eq. (S15) the amplitude is set by the elasticities of enzyme production, $a$ and recalcitrance, $g$.

#### *S5.5.2: Fitted inverse-age rate laws can have exponents different from 1*

In power-law fits of experimental and field rates, the power-law exponent with inverse age is often close to, but not exactly, one. The minimal model can account for these types of empirical exponents in the following ways.

**The value of $q$ is local in time when $c \neq 1$.** For a fitted law $k = b(\Delta + t)^{-c}$, the reciprocal is $1/k = (\Delta + t)^c/b$. By Eq. (S12), $q = d(1/k)/dt$; differentiating with respect to $t$ by the chain rule, with $d(\Delta + t)/dt = 1$,

$$q(t) = \frac{d}{dt}\left[\frac{(\Delta + t)^c}{b}\right] = \frac{c\,(\Delta + t)^{c-1}}{b} \cdot 1 = \frac{c\,(\Delta + t)^{c-1}}{b}. \qquad \text{(S18)}$$

For $c = 1$, $(\Delta + t)^0 = 1$ and $q = 1/b$, a constant. For $c \neq 1$, $q$ depends on $t$, and the data define a value of $q$ at each age.

**The depletion sensitivity is defined by elasticities at each age.** Taking logarithms of Eq. (S5),

$$\ln k = \ln \kappa - \ln \delta + \ln F - \ln R.$$

Differentiating with respect to $\ln C$ along the trajectory, with $\kappa$ and $\delta$ constant,

$$\frac{d\ln k}{d\ln C} = 0 - 0 + \frac{d\ln F}{d\ln C} - \frac{d\ln R}{d\ln C}.$$

The left side is $q$ (Eq. S7). By the chain rule, $d\ln F/d\ln C = (d\ln F/d\ln H)(d\ln H/d\ln C) = a\, d\ln H/d\ln C$, and by the definition of $g$, $-d\ln R/d\ln C = g$. Hence

$$q = a\,\frac{d\ln H}{d\ln C} + g.$$

Since $H = kC$, $\ln H = \ln k + \ln C$, and differentiating with respect to $\ln C$,

$$\frac{d\ln H}{d\ln C} = \frac{d\ln k}{d\ln C} + \frac{d\ln C}{d\ln C} = q + 1.$$

Substituting, $q = a(q + 1) + g = aq + a + g$. Subtracting $aq$ from both sides, $q - aq = a + g$, i.e. $q(1 - a) = a + g$, and dividing by $1 - a$,

$$q = \frac{a + g}{1 - a} \qquad \text{(S19)}$$

at each age, with $a$ and $g$ the local elasticities. No power law was used. A fitted exponent $c \neq 1$ therefore corresponds, within the model, to elasticities that change with age.

With constant elasticities the model gives an exponent of exactly 1 once $t \gg \Delta$ (Step 4). Taking logarithms of Eq. (S18),

$$\ln q = \ln c - \ln b + (c - 1)\ln(\Delta + t), \quad \text{so} \quad \frac{d\ln q}{d\ln(\Delta + t)} = c - 1,$$

which is negative for $c < 1$: $q$ falls with age. Because $q = d(1/k)/dt > 0$ still, the turnover time still grows, but by less per unit time as the material ages. To see what a falling $q$ requires, differentiate Eq. (S19). By the quotient rule, with $\partial(a + g)/\partial a = 1$ and $\partial(1 - a)/\partial a = -1$,

$$\frac{\partial q}{\partial a} = \frac{1 \cdot (1 - a) - (a + g) \cdot (-1)}{(1 - a)^2} = \frac{1 - a + a + g}{(1 - a)^2} = \frac{1 + g}{(1 - a)^2} > 0,$$

and, since $g$ appears only in the numerator,

$$\frac{\partial q}{\partial g} = \frac{1}{1 - a} > 0 \quad (a < 1).$$

Since $q$ increases with both $a$ and $g$, a falling $q$ requires that $a$, $g$ or both fall with age. A falling $a$ means that exoenzyme production becomes less tightly tied to the hydrolysis flux. A falling $g$ means that each further loss of carbon raises recalcitrance less, for example once the most labile components are gone. The converse, $c > 1$, means a rising $q$, as would follow if physical protection, such as association with minerals, grew in importance with age. As proposed in the main text, this is one way to read field rates in the oldest sediments that fall below a power-law extrapolation of shorter rate records.

#### *S5.6: What the model does not determine yet*

Rate data as presented in the main text and in published field studies constrain $q$ but not $a$ and $g$ separately. A given $q$ is produced by any pair on the line segment between enzyme feedback alone ($g = 0$, $q = a/(1 - a)$) and recalcitrance alone ($a = 0$, $g = q$). Separating the two will require new measurements in addition to degradation rates. From the model, these measurements could be, for example: (i) active exoenzyme concentration measured alongside the fermentation flux over time which would give $a$; and (ii) $k_E = \kappa E(0)/R$ measured at several stages of consumption of $C$ after supplying aged material with enzyme at its initial concentration $E(0)$ gives $R$ as a function of $C$ (through $k(0)/k_E = R/R(0)$), and hence $g = -d\ln R/d\ln C$.

### **Section 6: Media stock solutions**

Table S2: Trace element solution dissolved in 20 mM HCl, diluted 1000-fold into final media

| Chemical Name | Amount (mg/L) |
| --- | --- |
| $FeSO_4 \bullet 7H_2O$ | 2100 |
| $H_3BO_3$ | 30 |
| $MnCl_2 \bullet 4H_2O$ | 100 |
| $CoCl_2 \bullet 6H_2O$ | 190 |
| $NiCl_2 \bullet 6H_2O$ | 24 |
| $CuCl_2 \bullet 2H_2O$ | 2 |
| $ZnSO_4 \bullet 7H_2O$ | 144 |
| $Na_2MoO_4 \bullet 2H_2O$ | 36 |
| $NaVO_3$ | 3 |
| $Na_2WO_4 \bullet 2H_2O$ | 3 |
| $Na_2SeO_3 \bullet 5H_2O$ | 6 |

Table S3: Vitamin solution, diluted 1000-fold into final media

| **Chemical Name** | **Amount (mg/L)** |
| --- | --- |
| alpha-Lipoic acid (thioctic acid) | 100 |
| Biotin / D+ biotin | 30 |
| Ca-panthothenate (D+) | 100 |
| Cyanocobalamin | 10 |
| Folic acid | 100 |
| L-ascorbic acid | 100 |
| Nicotinamide adenine dinucleotide | 100 |
| Nicotinic acid (Niacin) | 100 |
| p/4-Aminobenzoic acid | 100 |
| Pyrodixine Hydrochloride | 100 |
| Riboflavin | 100 |
| Thiamine Hydrochloride | 100 |
| Thiamine pyrophosphate | 100 |
